# Persistent spines mark sites of future plasticity during continual motor learning

**DOI:** 10.64898/2026.12.13.748830

**Authors:** Poulomi Adhikari, Tzu-Hsien Liu, Zhao-Bo Tsai, Ping-Yen Wu, Shuo-Yen Chueh, Yu-Wei Wu

**Affiliations:** Molecular and Cell Biology, Taiwan International Graduate Program, Academia Sinica and Graduate Institute of Life Sciences, National Defense Medical University, Taipei, Taiwan; Institute of Molecular Biology, Academia Sinica, Taipei, Taiwan; Department of Life Sciences, College of Life Science, National Taiwan University, Taipei, Taiwan; Neuroscience Program in Academia Sinica (NPAS), Academia Sinica, Taipei, Taiwan; Genome and Systems Biology Graduate Program, College of Life Science, National Taiwan University, Taipei, Taiwan; Graduate Institute of Life Sciences, National Defense Medical University, Taipei, Taiwan; Interdisciplinary Neuroscience Program, Taiwan International Graduate Program (TIGP-INS), Academia Sinica, Taipei, Taiwan

**Keywords:** Continual motor learning, action–outcome learning, movement refinement, dendritic spine remodeling, primary motor cortex

## Abstract

Continual motor learning often requires adapting a familiar action to a new goal. How connections established during prior learning shape subsequent plasticity remains unclear. We combined a two-stage joystick task with longitudinal two-photon imaging of dendritic spines in mouse primary motor cortex. Mice learned a straight push and then either extended it or added an inward turn. Both tasks doubled the prescribed path length. Movement similarity and task success were dissociated. Mice extending the push initially reproduced the practiced trajectory more closely yet achieved lower success rates than those learning the turn. Across mice, larger drops in successful-trial counts were associated with higher early spine formation rates. The search for new ways to obtain a familiar reward may therefore drive spine formation. A larger fraction of spines formed and stabilized during initial learning persisted through push extension than through turn learning. Pooling dendrites across tasks revealed that subsequent remodeling was concentrated near these earlier spine sites. During turn learning, new spines that persisted were also enriched nearby. Together, these findings suggest that structural traces of prior learning mark where new connections are incorporated as familiar actions are adapted to new goals.

## Introduction

Learning a new motor skill often builds on actions acquired through prior experience^1,2^. A familiar movement can be extended or redirected to meet a new goal, and experience with shared task structure can facilitate subsequent learning^3,4^. Such adaptation involves exploring and refining movements through practice^5–8^. Continual learning therefore requires the brain to accommodate new demands while retaining the benefits of prior experience. In motor cortex, population activity develops reproducible patterns associated with learned movements^9,10^, and prior learning can leave persistent traces in preparatory activity while different task contexts recruit distinct patterns^11–14^. Computational approaches address the coexistence of earlier and later learning by constraining changes to important parameters or allocating processing among specialized components^15–19^. How this balance is reflected in the structural history of individual synapses remains unclear.

Dendritic spines offer a window into structural changes during motor learning^20–23^. Training promotes rapid spine formation, followed by selective stabilization of a subset that can persist long after acquisition^24–26^. Manipulations that increase survival of newly formed spines can enhance motor learning^27^, whereas optical shrinkage of learning-potentiated spines can disrupt an acquired skill^28^. Newly formed spines receiving corticocortical and thalamocortical inputs differ in their patterns of formation and persistence during skill learning^29^. Learning-induced spines can also show task-biased activity and remain present during acquisition of another task^30^. Together, these findings indicate that earlier learning can leave persistent and functionally diverse structural traces, but they do not establish how those traces relate to subsequent remodeling.

The location of synaptic changes may provide another dimension of learning-related plasticity^31,32^. Local signaling can facilitate plasticity at neighboring sites^33–35^, and repeated motor practice promotes clustered spine formation^36^, whereas different tasks can recruit formation on different dendritic branches^37^. New spines can form near potentiated, movement-related inputs^38^, and local synaptic coactivity is associated with synaptic strengthening and spine elimination during motor learning^39,40^. These observations suggest that remodeling is spatially organized, raising the possibility that existing structural features may help identify dendritic regions where subsequent changes occur.

Local dendritic plasticity may also link successive experiences. In retrosplenial cortex, spine turnover before learning predicts the locations of later clustered additions^41^, and contextual memories formed close in time can recruit overlapping dendritic segments^42^. In a preprint, spine formation, elimination and new-spine clustering were observed within persistent dendritic turnover zones during rule switching in secondary motor cortex^43^. These studies indicate that plasticity can recur within local dendritic regions across experiences. However, how individual spines established during initial motor learning relate to the location of later remodeling when a familiar action is modified remains unclear.

Here, we combined a two-stage joystick task with longitudinal two-photon imaging of dendritic spines in mouse primary motor cortex. Mice first learned a straight push and then either extended it or added an inward turn. Both tasks doubled the prescribed path length. Although push extension preserved the original movement direction, it initially yielded a lower success rate than turn learning. Conversely, mice learning the turn readily obtained rewards while their movements remained less refined. This dissociation allowed us to examine how reward acquisition and movement refinement relate to structural plasticity. Across mice, larger drops in successful-trial counts at the switch were associated with higher early spine formation rates. A larger fraction of spines formed and stabilized during initial learning persisted through push extension than through turn learning. When dendrites were pooled across tasks, subsequent remodeling was concentrated near the sites of these earlier spines. During turn learning, new spines that persisted were also enriched nearby. These findings identify persistent spines as landmarks of dynamic dendritic neighborhoods across successive stages of motor learning.

## Results

### Movement geometry shapes task difficulty and learning outcomes

How does the geometry of a movement influence the ability to achieve a motor goal? We trained head-fixed mice to manipulate a joystick with their left forepaw to reach a designated target for a water reward (**Fig. 1a,b** and **Extended Data Fig. 1a**). During the initial stage of training (Stage 1, Priming), mice learned to push the joystick 4 mm forward in daily 30-min sessions (**Fig. 1c**). Once mice had mastered this movement, we varied movement distance, joystick resistance and movement direction to examine how these demands influenced performance (**Fig. 1d**).

**Figure 1.**
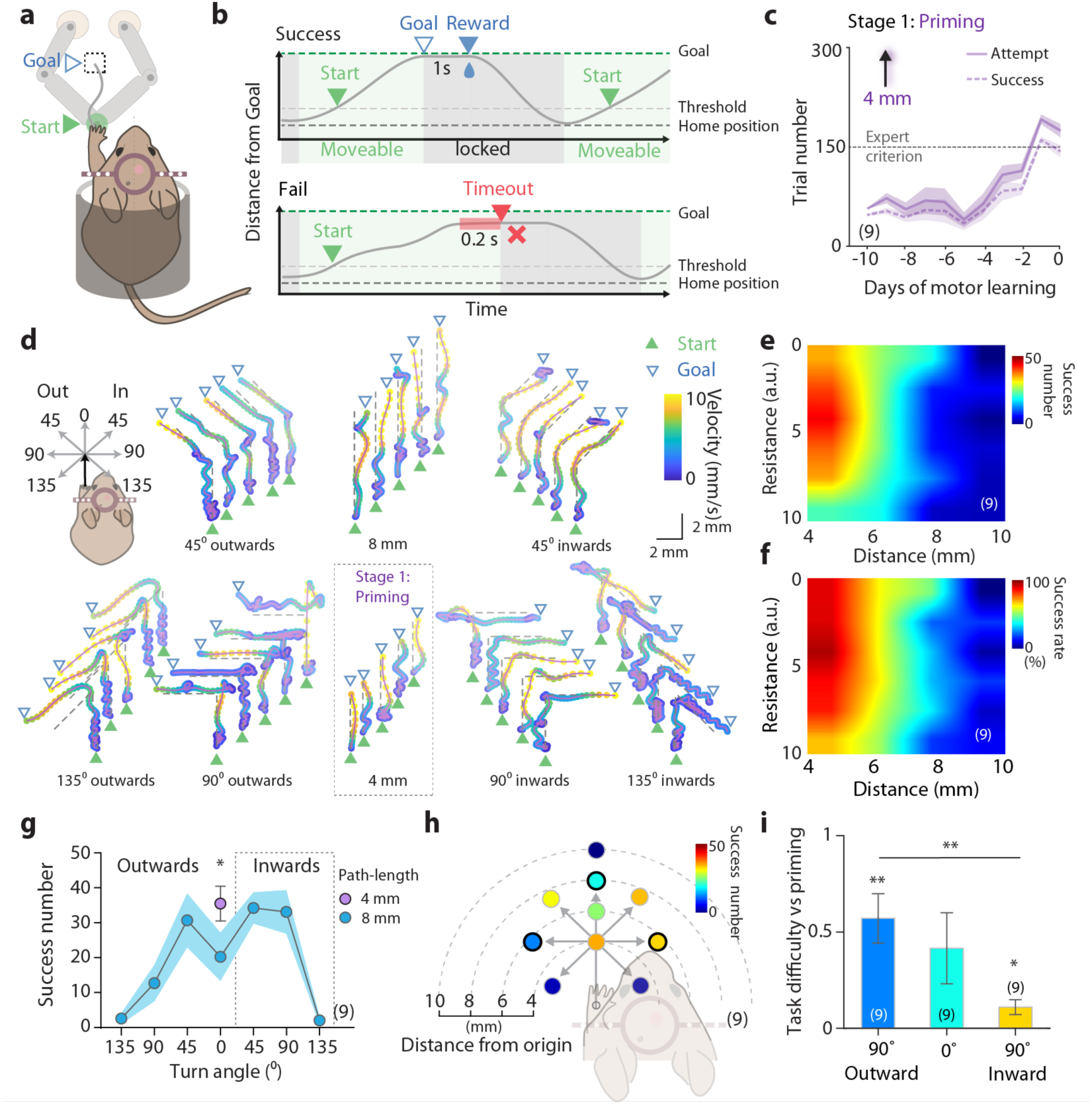
Movement geometry and joystick resistance shape task performance. **a,** Mice moved a joystick with the left forepaw to reach a programmable goal for water. **b,** During 30-min sessions, crossing the displacement threshold initiated a trial. Reaching the goal triggered reward delivery. Inactivity for more than 0.2 s triggered a timeout and automatic return to the home position. **c,** Daily attempted (solid) and successful (dashed) trials during Priming, a 4-mm forward push. Day 0 marks the final session. The horizontal dashed line marks 150 attempts. **d,** Successful trajectories colored by velocity. Green and blue triangles mark start and goal positions, respectively. Dashed lines show prescribed paths. Scale bars, 2 mm. **e,f,** Successful-trial count (e) and success rate (f, percentage of attempts rewarded) by distance and resistance (arbitrary units, a.u.). **g,** Successful-trial counts across turn angles for 8-mm paths (blue). The asterisk at 0° compares the 8-mm straight push with the 4-mm Priming reference (purple). **h,** Successful-trial counts by goal position. Dashed arcs indicate distances from the starting position. **i,** Relative difficulty, calculated per mouse as the Priming success rate minus the success rate for each 8-mm path. Colors match h. Two-sided Wilcoxon signed-rank tests compared differences with zero (90° outward, *P* = 0.0039, straight, *P* = 0.13, 90° inward, *P* = 0.028) and between paths (outward versus inward, *P* = 0.0078). Probes in e–i lasted 5 min per condition after mice reached the Priming criterion. In c and e–i, *n* = 9 mice. Data in c, g and i are mean ± s.e.m. \**P* < 0.05, \*\**P* < 0.01.

In a series of 5-min probe sessions in nine expert mice, increasing movement distance or joystick resistance reduced the number of successful trials and the fraction of attempts that earned a reward (**Fig. 1e,f**). Longer movements also reduced the total number of attempts (**Extended Data Fig. 1b**). Movement direction introduced an additional constraint. Even when the prescribed path length was held constant at 8 mm, mice completed more successful trials when the movement incorporated a 45° or 90° inward turn than when it continued straight ahead (**Fig. 1g,h**). Directional differences were particularly apparent for 90° turns. Although the inward and outward targets were equally distant from the starting position, mice were considerably more successful when turning toward the body midline. The reduction in success rate relative to Priming was smaller for inward than for outward turns (*P* = 0.0078, **Fig. 1i**), despite comparatively modest differences in trial attempts (**Extended Data Fig. 1c**). Thus, movement geometry imposed distinct constraints on motor performance, such that redirecting a practiced movement could be easier than extending it along its original direction.

Mice also differed in how readily they acquired the initial forward push (**Extended Data Fig. 2a–c**). Expert mice (Ex, n = 23) rapidly increased their trial attempts and successful-trial counts, reaching the 150-attempt threshold earlier than non-expert mice (NEx, n = 9). With practice, their movements became straighter and more stereotyped. NEx mice also improved, although their progress was slower and their trajectories remained more variable. Non-learners (NL, n = 3) showed little improvement and never reached the 150-attempt threshold (**Extended Data Fig. 2d,e**). These distinct learning profiles allowed us to examine how structural plasticity relates to different degrees of skill acquisition. To establish a common level of proficiency before introducing a new motor demand, we advanced only expert mice that completed at least 150 attempts per session on two consecutive days to Stage 2.

### Reward acquisition and movement refinement follow distinct trajectories during continual learning

We randomly assigned 16 expert mice to one of two Stage 2 tasks with identical prescribed path lengths (n = 8 mice per task, **Fig. 2a–c**). The inward turn (InT) required a 4-mm forward push followed by a 4-mm movement toward the body midline, whereas the long push (LoP) required an 8-mm forward movement. Although LoP preserved the direction of the practiced action, it initially proved more challenging. In the first Stage 2 session, mice made comparable numbers of attempts in the two tasks (*P* = 0.83, **Fig. 2d**), yet success rates were lower in LoP than in InT (*P* = 0.0499, **Fig. 2e**). Success rates fell at the transition to LoP (*P* = 0.016), whereas mice learning InT maintained success rates close to their Priming levels. Thus, extending a familiar movement posed a greater initial challenge to reward acquisition than introducing a new directional component.

**Figure 2.**
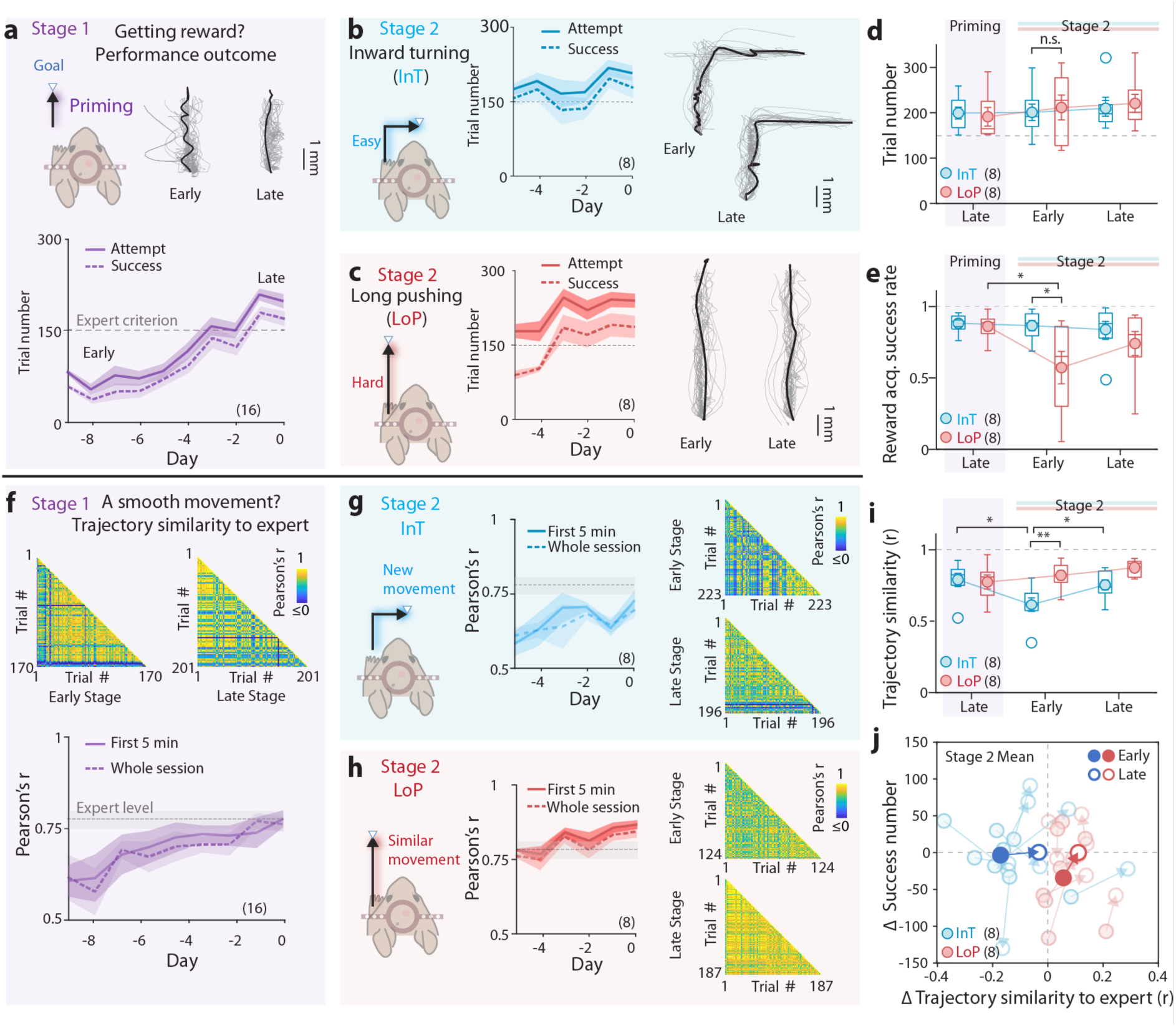
Movement similarity and success dissociate at the task switch. **a–c,** Representative early and late trajectories and daily attempted (solid) and successful (dashed) trials during Priming (a), inward turn (InT, b) and long push (LoP, c). Horizontal dashed lines mark 150 attempts. Day 0 marks the last session of each stage. Scale bars, 1 mm. **d,e,** Attempts (d) and success rates (e) in the last Priming session and the first and last sessions of Stage 2. Between-task *P* values at these time points were 0.49, 0.83 and 0.72 in d and 0.65, 0.0499 and 0.38 in e. Success rates fell at the switch to LoP (*P* = 0.016) and rose from early to late LoP (*P* = 0.055). All other within-task comparisons between successive time points in d and e gave *P* > 0.5. **f–h,** Matrices show trial-to-trial correlations within early and late sessions of Priming (f), InT (g) and LoP (h). Curves show similarity (Pearson’s *r*) to each mouse’s task-specific expert template during the first 5 min (solid) or entire session (dashed). Gray lines and bands mark final Priming similarity. **i**, Trajectory similarity during the first 5 min of each session shown in d and e, calculated relative to each mouse’s expert template for the corresponding task. Similarity fell at the switch to InT (P = 0.039) and subsequently increased (P = 0.016). Corresponding LoP values were P = 0.31 and P = 0.15. Early similarity was lower in InT than in LoP (P = 0.0047). **j**, Changes in task-specific trajectory similarity and successful-trial count relative to the final Priming session (Stage 2 minus late Priming). Arrows connect early (filled) and late (open) values for individual mice (light) and group means (dark). In a and f, *n* = 16 mice. In b–e and g–j, *n* = 8 mice per task. Curves and shading show mean ± s.e.m. Boxes show medians and interquartile ranges (IQRs). Whiskers extend to the outermost observations within 1.5 × IQR of the quartiles. Comparisons used two-sided exact Wilcoxon signed-rank tests within tasks and two-sided Mann–Whitney *U* tests between tasks. \**P* < 0.05, \*\**P* < 0.01. n.s., not significant.

We next examined how mice refined their movements as they learned each task. For each mouse, we constructed a task-specific expert template by averaging its 10 best trajectories for that task (**Extended Data Fig. 3**). We then calculated the Pearson correlation between each trial trajectory and the corresponding expert template, providing a measure of how closely individual movements approached the animal’s best performance for each task. During Priming, trajectory similarity progressively increased, reflecting the development of a reproducible forward movement (**Fig. 2f**).

The transition to Stage 2 revealed distinct patterns of movement refinement. In InT, trajectory similarity declined at the task switch (*P* = 0.039) and subsequently increased with practice (*P* = 0.016, **Fig. 2g,i**). Thus, although mice readily obtained rewards after the switch, their movements initially differed substantially from the skilled turns they subsequently developed. In contrast, LoP mice produced trajectories that closely resembled their task-specific expert movements from the outset, consistent with the shared directional structure of the two tasks (**Fig. 2h,i**). Despite their lower initial success rates, LoP mice exhibited greater trajectory similarity than InT mice during the first 5 min of Stage 2 (*P* = 0.0047, **Fig. 2i**).

Examining changes in trajectory similarity and successful-trial counts together revealed two distinct courses of behavioral adaptation (**Fig. 2j**). In InT, mice maintained reward acquisition near Priming levels while progressively refining the newly required movement. In LoP, mice initially exhibited relatively refined movement patterns but obtained fewer rewards. Subsequent improvement was characterized primarily by the recovery of reward acquisition, accompanied by further movement refinement.

Together, these findings demonstrate that acquiring a reward and refining the movement used to obtain it can follow distinct learning trajectories. Mice could successfully reach a new goal before developing a refined movement pattern, or produce a relatively refined movement while struggling to obtain the reward. This behavioral dissociation allowed us to investigate how the demands of reward acquisition and movement refinement relate to structural plasticity during continual motor learning.

### Spine remodeling declines during initial motor learning

To identify the structural changes that preceded the task switch, we tracked individual spines on apical dendrites in layer 1 of the primary motor cortex (MOp). We used two-photon imaging to follow the same dendritic segments from habituation through Priming in 12 Ex, 3 NEx and 3 NL mice (**Fig. 3a–d**). This allowed us to examine the early remodeling and subsequent stabilization reported during motor learning^24–27^ across mice with different learning outcomes.

**Figure 3.**
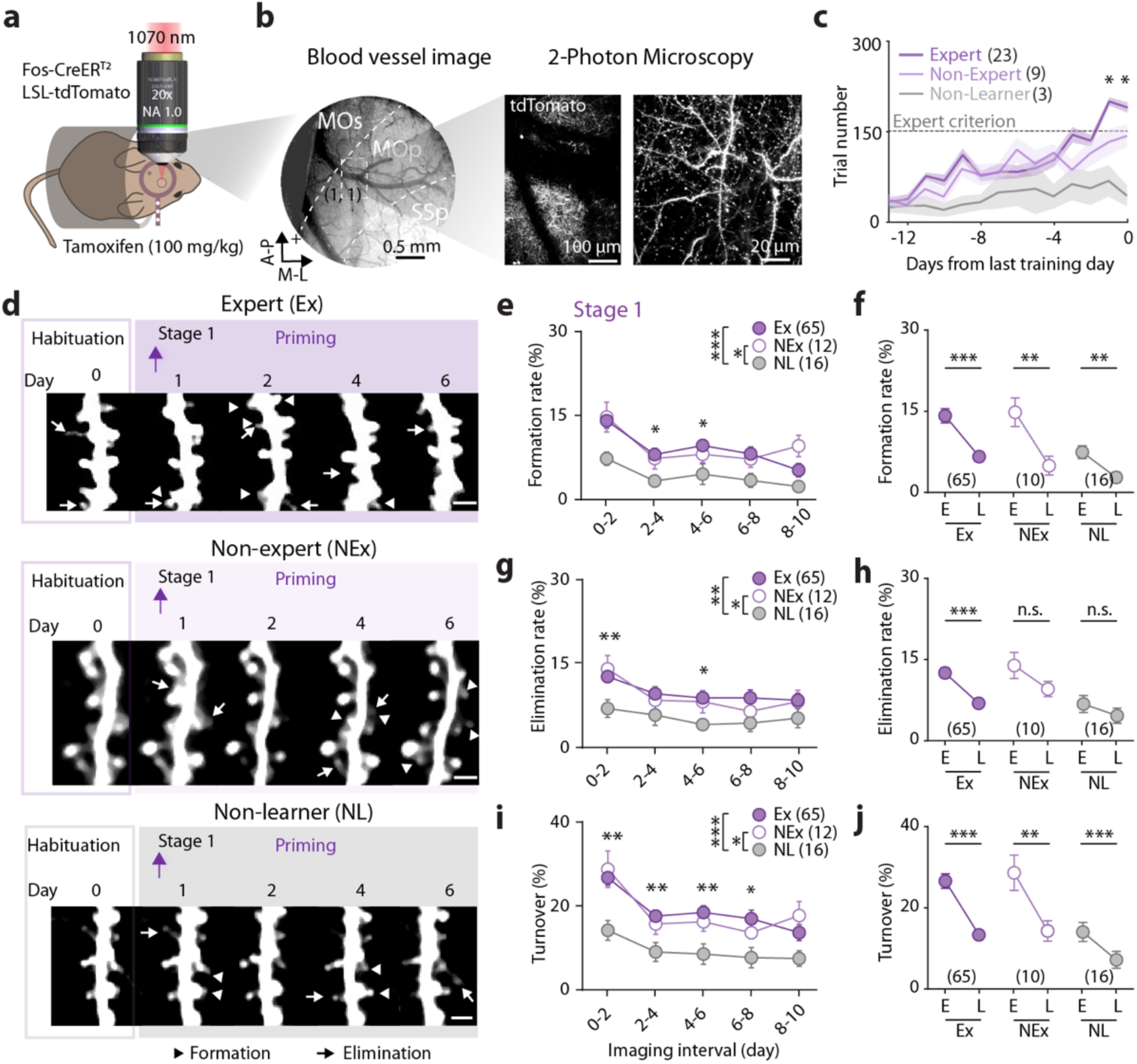
Spine remodeling in primary motor cortex declines during Priming. **a,** Targeted recombination in active populations (TRAP) labeled neurons active in the home cage in Fos-CreER^T2^ mice carrying the LSL-tdTomato reporter. We followed their dendrites by two-photon imaging. **b,** Vascular map of secondary motor (MOs), primary motor (MOp) and primary somatosensory (SSp) cortex, tdTomato-labeled neurons and dendritic spines. Scale bars from left to right, 0.5 mm, 100 μm and 20 μm. **c,** Daily attempts by experts (Ex, 23 mice), non-experts (NEx, 9 mice) and non-learners (NL, 3 mice). Day 0 marks the last Priming session, the second consecutive day with at least 150 attempts (dashed line) for Ex mice. **d,** Dendrites at habituation (day 0) and on Priming days 1, 2, 4 and 6. Arrowheads mark formation and arrows mark elimination. Scale bars, 2 μm. **e–j,** Formation (e,f), elimination (g,h) and turnover (i,j) in Ex (65 dendrites, 12 mice), NEx (12 dendrites, 3 mice) and NL (16 dendrites, 3 mice). **e,g,i,** Rates over 2-day intervals. Mixed models of ranks tested group, interval and interaction effects with a random intercept per dendrite. Asterisks above time points in c, e, g and i compare Ex and NL following Kruskal–Wallis tests (*P* < 0.05). Brackets beside labels compare Ex and NEx with NL. Ex and NEx did not differ significantly. Pairwise comparisons used two-sided Wilcoxon rank-sum tests with Bonferroni correction for three pairs. **f,h,j,** First (E) and last (L) available 2-day intervals within days 0–10 for 65 Ex, 10 NEx and 16 NL dendrites (two-sided Wilcoxon signed-rank tests). Data are mean ± s.e.m. across mice in c and dendrites in e–j. \**P* < 0.05, \*\**P* < 0.01, \*\*\**P* < 0.001. n.s., not significant.

In expert mice, spine formation, elimination and turnover declined from the first to the last available 2-day imaging interval (*P* = 4.8 × 10⁻⁶, 1.0 × 10⁻⁴ and 6.9 × 10⁻⁸, respectively, 65 dendrites, two-sided Wilcoxon signed-rank tests, **Fig. 3e–j**). Formation and turnover also declined in NEx mice and in NL mice, whose rates were low even early in training (NL, *P* = 0.0042 and 3.1 × 10⁻⁵, respectively). The decline in elimination did not reach significance in NEx mice (*P* = 0.11, 10 paired dendrites) or NL mice (*P* = 0.13, 16 paired dendrites).

Across the full time course, imaging interval was associated with formation, elimination and turnover (*P* = 1.2 × 10⁻⁷, 2.0 × 10⁻⁴ and 2.2 × 10⁻¹², respectively, rank-based mixed-effects models). The corresponding *P* values for group were 0.050, 0.0070 and 9.0 × 10⁻⁴. No group-by-interval interaction reached significance. As early remodeling also occurred in mice that did not attain expertise, we asked how the extent of spine formation related to each animal’s performance.

### Spine remodeling accompanies changing demands during continual motor learning

Having established that reward acquisition and movement refinement could follow distinct learning trajectories, we next asked how spine remodeling accompanied these changing behavioral demands. We first examined whether the relationship between spine formation and reward acquisition differed between learning a new action and adapting a familiar one. During Priming, mice that completed more successful trials over the first two training days exhibited higher rates of spine formation (Spearman’s ρ = 0.51, *P* = 0.030, n = 18 mice, **Fig. 4a,b**), consistent with previous findings^24^.

**Figure 4.**
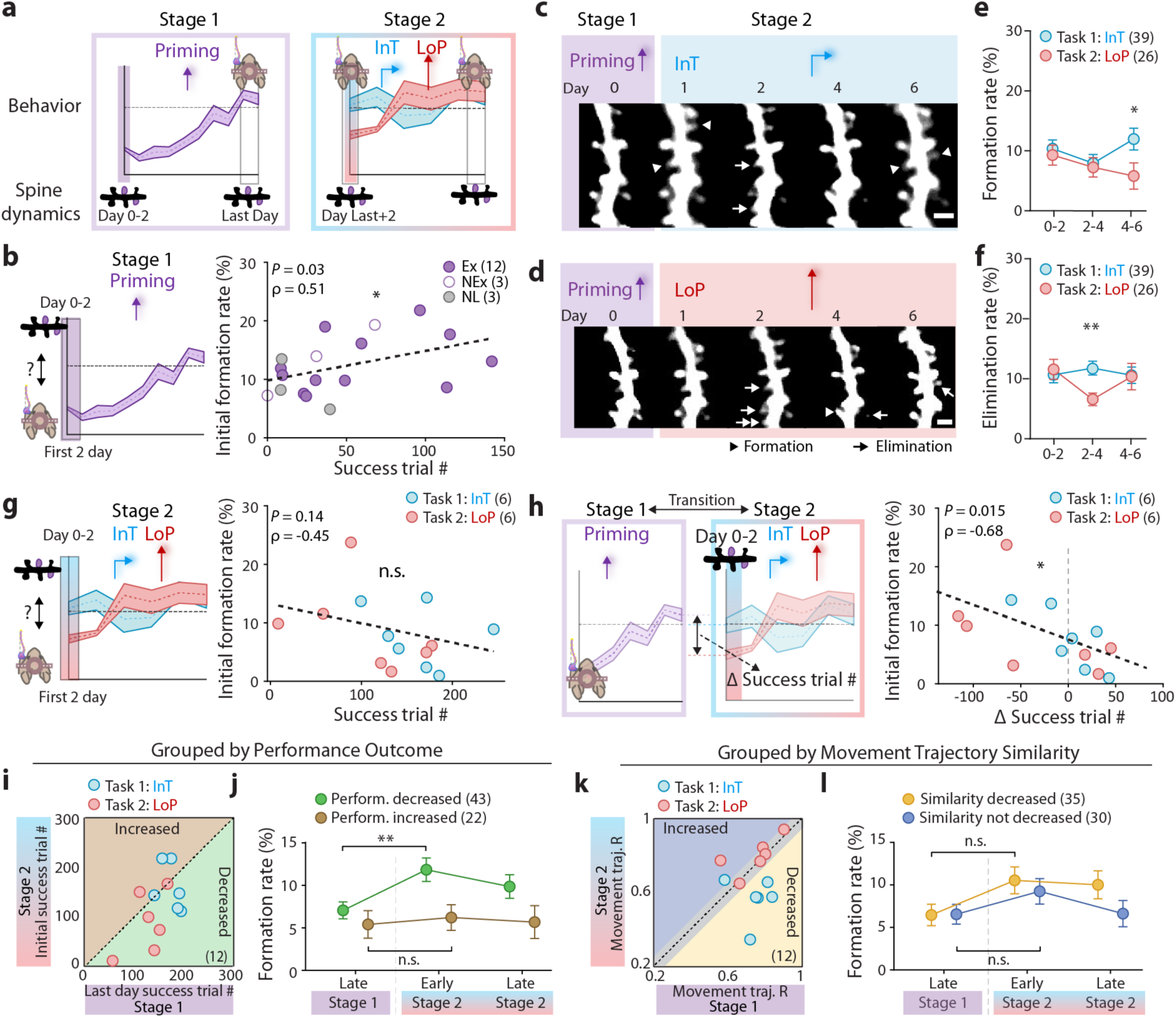
Early spine formation tracks changes in reward acquisition. **a,** Behavioral measurements and spine imaging during Priming (Stage 1) and inward turn (InT) or long push (LoP) learning (Stage 2). **b,** Initial formation rate (days 0–2) versus mean daily successful-trial count over the first two days of Priming (12 experts, 3 non-experts and 3 non-learners). **c,d,** Dendrites in InT (c) and LoP (d) from the final Priming image (day 0) through day 6 of Stage 2. Arrowheads mark formation and arrows mark elimination. Scale bars, 2 μm. **e,f,** Formation (e) and elimination (f) in Stage 2 (InT, 39 dendrites from 6 mice, LoP, 26 dendrites from 6 mice). Two-sided Wilcoxon rank-sum tests compared tasks at each interval. **g,h,** Initial formation rate versus mean daily successful-trial count over the first two days of Stage 2 (g) or this mean minus the final Priming count (h). Each point in b, g and h represents one mouse, with formation averaged across dendrites. Dashed lines guide the eye. *ρ* denotes Spearman’s rank correlation coefficient. **i,j,** Successful-trial counts across the switch (i) and formation rates (j) grouped by decreased (43 dendrites, 7 mice) or increased counts (22 dendrites, 5 mice). **k,l,** Trajectory similarity (k) and formation rates (l) grouped by whether similarity decreased (35 dendrites, 5 mice) or did not decrease (30 dendrites, 7 mice). In g, h, i and k, *n* = 6 mice per task. Dashed diagonals in i and k mark equality. In j and l, rates span the last Priming interval and first and last intervals of Stage 2. Brackets compare late Priming with early Stage 2 (two-sided Wilcoxon signed-rank tests). Data in e, f, j and l are mean ± s.e.m. Dendrite-level tests treat dendrites as independent. *P* values are given in the plots or Results. \**P* < 0.05, \*\**P* < 0.01. n.s., not significant.

We continued imaging the same dendritic segments in 12 expert mice as they switched to InT or LoP (**Fig. 4c,d**). During the first two days of Stage 2, the number of successful trials showed no significant correlation with spine formation across mice (ρ = −0.45, *P* = 0.14, **Fig. 4g**). At this stage, however, mice had already acquired an effective action for obtaining a reward. We therefore considered how the effectiveness of that action changed when the new task was introduced. Relative to each mouse’s final Priming session, larger reductions in successful-trial counts were associated with higher rates of early spine formation (ρ = −0.68, *P* = 0.015, **Fig. 4h**). Thus, the behavioral correlate of spine formation shifted from the acquisition of rewards during initial learning to the disruption of reward acquisition when the goal changed.

We next examined how spine formation changed on individual dendrites across the task switch. In the seven mice whose successful-trial counts fell, formation increased from late Priming to early Stage 2 (*P* = 0.003, 43 dendrites, two-sided Wilcoxon signed-rank test). We observed no corresponding increase in the five mice whose counts rose (22 dendrites, **Fig. 4i,j**). Grouping mice according to the initial change in movement refinement, assessed by trajectory similarity to their respective task-specific expert templates, revealed no comparable increase in either group (**Fig. 4k,l**). These observations suggest that renewed spine formation accompanies the challenge of restoring reward acquisition when a previously effective action loses its effectiveness.

As training progressed, differences in structural remodeling emerged between the two tasks. Formation and elimination rates were comparable during the first two days of Stage 2. InT mice subsequently exhibited higher elimination during days 2–4 (*P* = 0.004), followed by higher formation during days 4–6 (*P* = 0.039, two-sided Wilcoxon rank-sum tests, 39 InT and 26 LoP dendrites from six mice per task, **Fig. 4e,f**). Sampled dendritic length and spine density were comparable between tasks and across groups defined by changes in reward acquisition or movement refinement (**Extended Data Fig. 4**).

These later differences emerged as mice continued to refine their movements. Although both tasks required an increase in movement amplitude, InT additionally required coordinating a familiar forward push with a new directional component. Mice learning the turn had maintained reward acquisition relatively well at the task switch, yet their movements initially showed a greater departure from their own expert trajectories (**Fig. 2g–i**). The subsequent elevation of spine elimination and formation during InT raises the possibility that continued structural remodeling supports the reorganization and refinement of movement execution.

Together, these findings suggest that the structural demands of continual motor learning evolve over time. Early spine formation was associated with the disruption of reward acquisition, whereas later remodeling may contribute to the continued refinement of movements required to achieve the new goal.

### Prior and newly formed spines exhibit complementary patterns of retention

The emergence of new structural changes during subsequent learning raised a further question. Which synaptic connections established during prior learning are retained as animals adapt an existing skill, and which newly formed connections persist as they acquire an effective action?

We first examined the fate of spines during Priming. Pre-existing spines were relatively stable, whereas a subset of newly formed spines was progressively eliminated over subsequent days (**Fig. 5a–c**). We classified new spines as eliminated (eNS) if they disappeared during Priming or persistent (S1-pNS) if they remained at the end of Stage 1. Selective stabilization of newly formed spines has been associated with lasting motor memories^24–26,30^. More than half of the spines first observed on days 1 and 2 persisted to the end of Priming, with similar retention in mice subsequently assigned to InT and LoP (**Extended Data Fig. 5a**). The two groups therefore entered Stage 2 with comparable initial stabilization of newly formed spines.

**Figure 5.**
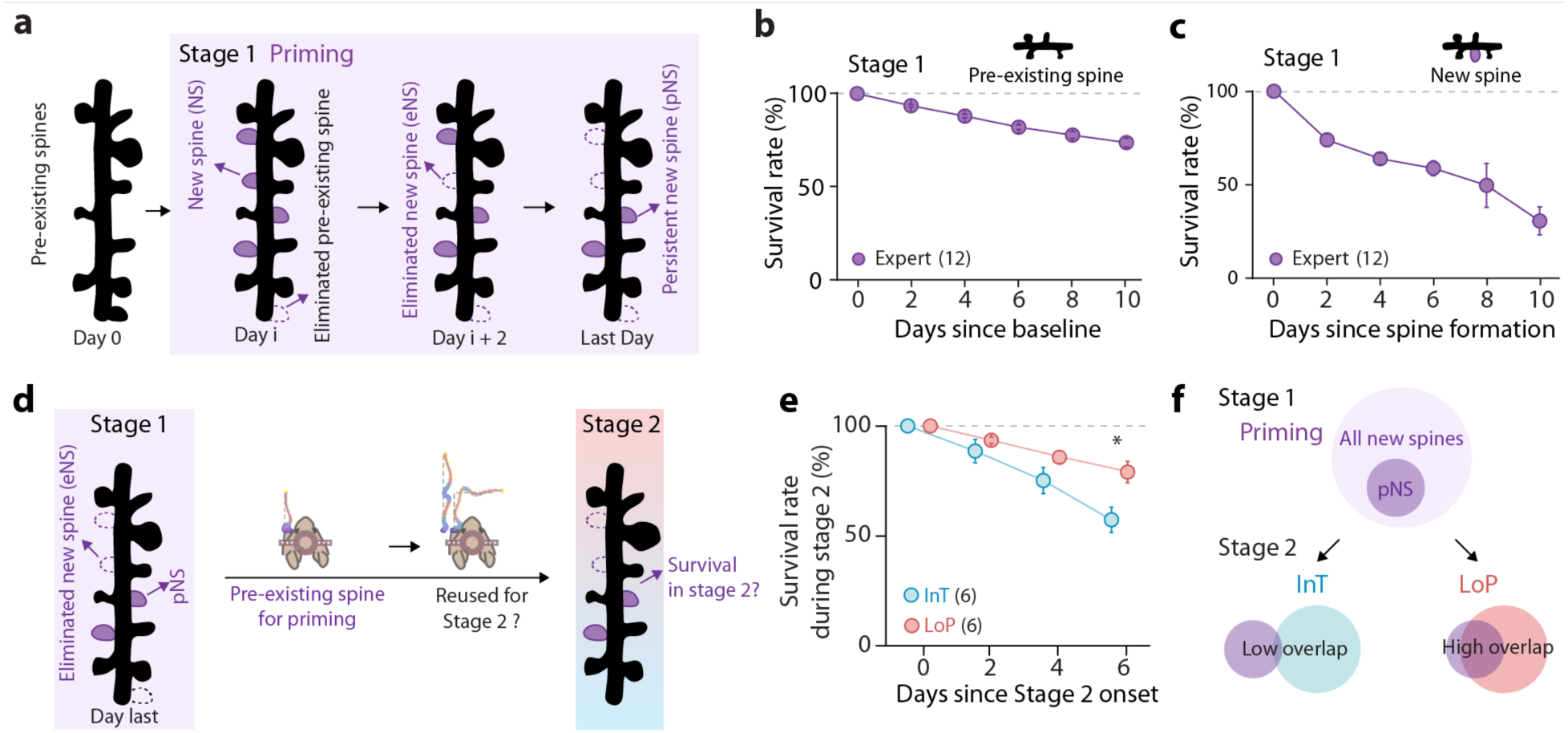
Survival of new spines during Priming and after the task switch. **a,** New spines (NS) formed during Priming (Stage 1) were classified as eliminated (eNS) if they disappeared by the end of Priming or persistent (S1-pNS) if they remained. **b,c,** Survival of pre-existing (b) and new (c) spines in 12 expert mice. Day 0 denotes baseline imaging in b and the first appearance of each spine in c. Survival was normalized to 100% on day 0. Curves extend to day 10. Friedman tests included only days 2, 4 and 6, when all mice contributed data (d.f. = 2 for both tests). Survival declined for both pre-existing spines (χ² = 24.0, *P* = 6.1 × 10⁻⁶) and new spines (χ² = 17.2, *P* = 1.9 × 10⁻⁴). **d,** Tracking S1-pNS from the end of Priming into Stage 2. **e,** Survival of S1-pNS from the onset of Stage 2 during inward turn (InT, blue) or long push (LoP, red) learning (*n* = 6 mice per task). On day 6, retention was higher in LoP than in InT (78.6 ± 4.8% versus 56.9 ± 5.7%, two-sided Mann–Whitney *U* test, *P* = 0.016). A rank-based repeated-measures mixed model with a random intercept for mouse tested the effects of day (*P* = 2.0 × 10⁻⁶), task (*P* = 0.51) and their interaction (*P* = 0.58). **f,** Proposed relationship between retention of S1-pNS and the extent to which the modified movement overlaps with the practiced push. LoP preserves more of the original movement than InT. Functional reuse of individual spines was not measured. Data are mean ± s.e.m. \**P* < 0.05.

We then tracked S1-pNS as mice learned the modified actions (**Fig. 5d**). Although survival declined during subsequent learning, mice extending the practiced push retained a larger fraction of these spines than mice learning the inward turn. By day 6 of Stage 2, LoP mice retained 78.6 ± 4.8% of S1-pNS, compared with 56.9 ± 5.7% in InT mice (mean ± s.e.m., *P* = 0.016, two-sided Mann–Whitney U test, n = 6 mice per task, **Fig. 5e**). LoP preserved the original movement direction throughout the extended push, whereas InT incorporated a new directional component. Greater retention during push extension suggests that synaptic structures established through prior learning may preferentially persist when previously acquired movement components remain useful for achieving a new goal (**Fig. 5f**).

We next asked whether the survival of spines newly formed during Stage 2 (S2-NS) followed a similar pattern. We tracked each new spine from its first appearance and found comparable survival across the two tasks (**Extended Data Figs. 5b** and **6a,b**). A different pattern emerged when mice were grouped according to the initial change in reward acquisition. The time course of spine survival differed between mice whose successful-trial counts fell and those whose counts rose at the task switch (group-by-day interaction, *P* = 0.0066). Six days after formation, mice that had experienced a reduction in successful trials retained 51.3 ± 8.6% of their new spines (41 dendrites from seven mice), compared with 19.4 ± 9.4% in mice whose successful-trial counts increased (17 dendrites from five mice, *P* = 0.031, two-sided Mann–Whitney U test, **Extended Data Fig. 6c**). Grouping mice by the initial change in movement refinement revealed no corresponding difference in spine survival (**Extended Data Fig. 6d**).

**Figure 6.**
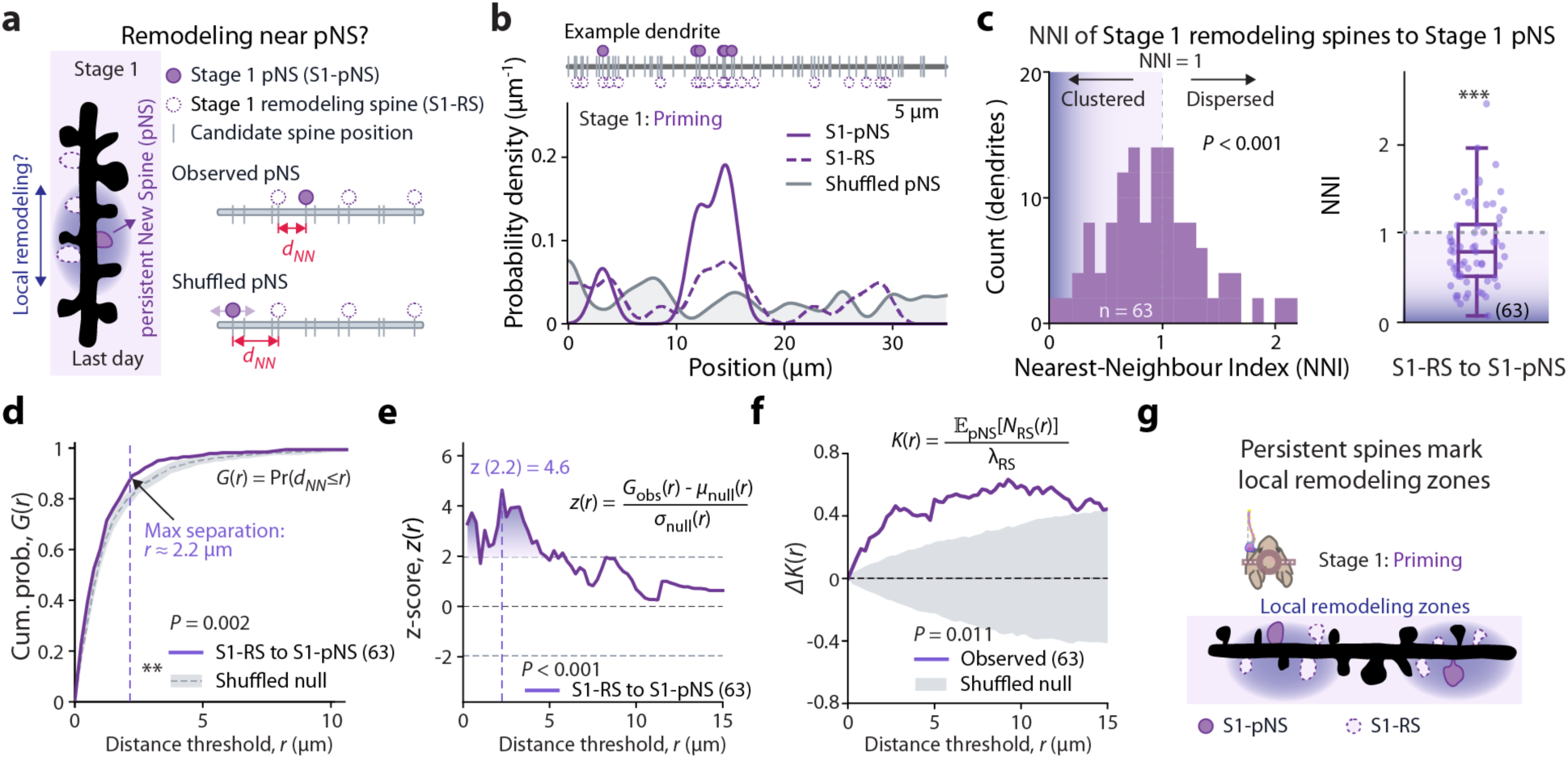
Persistent new spines mark sites of local remodeling during Priming. **a,** Nearest-neighbor analysis of Stage 1 remodeling spines (S1-RS, dashed purple outlines) relative to persistent new spines formed during Priming (S1-pNS, filled purple circles). Gray ticks mark candidate spine positions and d_NN_ denotes the nearest-neighbor distance. Within-dendrite permutations preserved occupied spine positions. **b,** Spine positions along an example dendrite and probability densities for S1-pNS, S1-RS and shuffled pNS. Scale bar, 5 μm. **c,** Distribution (left) and box plot (right) of the nearest-neighbor index (NNI) across 63 dendrites. NNI is the observed mean nearest-neighbor distance divided by the mean shuffled distance. Values below 1 indicate greater proximity than expected by chance (median NNI = 0.78, *P* = 1.3 × 10⁻⁴, one-sided Wilcoxon signed-rank test of log₂(NNI) against zero). Points represent dendrites. Boxes show the median and interquartile range (IQR), and whiskers extend to the most extreme observations within 1.5 × IQR of each quartile. **d,** Cumulative probability *G*(*r*) of a nearest neighbor within distance *r*. The largest separation from the shuffled distribution occurred at *r* ≈ 2.2 μm. **e,** Standardized deviation of *G*(*r*) from the shuffled mean, *z*(*r*) = [*G*_obs_(*r*) − *μ*_null_(*r*)]/*σ*_null_(*r*). The peak was *z* = 4.6 at *r* = 2.2 μm. Shading marks *z*(*r*) > 2 and horizontal dashed lines mark ±2. **f,** Excess of the observed cross-*K* function over the shuffled median, Δ*K*(*r*) = *K*_obs_(*r*) − median[*K*_null_(*r*)]. Gray bands in d and f span the 5th–95th percentiles of shuffled curves, centered on the shuffled median in f. One-sided global Monte Carlo tests with 1,000 permutations gave *P* = 0.002 (d), *P* < 0.001 (e) and *P* = 0.011 (f). **g,** Schematic of local remodeling near S1-pNS during Priming. \*\**P* < 0.01, \*\*\**P* < 0.001.

Thus, the initial disruption of reward acquisition was associated with both an increase in spine formation and the subsequent stabilization of a larger fraction of these new connections. These findings suggest two complementary principles of structural retention during continual motor learning. The continued relevance of previously acquired movement components may favor the preservation of established connections, whereas the need to update an action–outcome relationship may promote the formation and stabilization of new ones.

### Persistent spines mark sites of local remodeling during initial learning

The coexistence of retained and newly formed spines prompted us to ask how these structural changes were organized along individual dendrites. Motor learning can promote the clustered formation and stabilization of neighboring spines^36^, and potentiation at individual synapses can facilitate plasticity at nearby sites through spatially restricted signaling^33,34^. Learning-related spinogenesis can also occur near potentiated, movement-related spines^38^. These observations raised the possibility that spines stabilized during learning mark local dendritic neighborhoods in which further structural changes occur.

We first examined the spatial relationship between persistent new spines (S1-pNS) and sites of remodeling during Priming (S1-RS), comprising sites of spine formation and elimination (**Fig. 6a,b**). For each remodeling site, we measured the distance along the dendrite to the nearest S1-pNS. We excluded self-pairs and coincident positions and compared the observed distances with 1,000 matched permutations that preserved occupied spine positions on each dendrite. The nearest-neighbor index (NNI), defined as the observed mean nearest-neighbor distance divided by the mean across permutations, quantified proximity relative to the matched null. An NNI below 1 indicated that remodeling occurred closer to persistent spines than expected by chance.

During Priming, remodeling sites were preferentially located near S1-pNS (median NNI = 0.78, n = 63 dendrites, *P* = 1.3 × 10⁻⁴, **Fig. 6c**). The cumulative nearest-neighbor distribution, G(r), showed an excess of short distances, with the largest separation from the randomized distribution at approximately 2.2 μm (*P* = 0.002, **Fig. 6d**). The standardized deviation peaked at the same distance (z = 4.6, *P* < 0.001, **Fig. 6e**), and cross-K analysis provided complementary evidence of local enrichment (*P* = 0.011, **Fig. 6f**).

We found no evidence that S1-pNS themselves clustered with one another (median NNI = 1.14, n = 55 dendrites, *P* = 0.866, **Extended Data Fig. 8a,b**). Thus, individual persistent spines marked sites of local structural remodeling during the stage in which they formed (**Fig. 6g**). This spatial organization suggested that the stabilization of a new connection could coexist with continued plasticity in its immediate dendritic neighborhood.

We next asked whether these neighborhoods retained their association with structural plasticity when mice encountered a new motor demand.

### Persistent spines mark sites of subsequent structural remodeling

To determine whether the spatial organization established during Priming extended across the task switch, we mapped Stage 2 remodeling spines (S2-RS) relative to the positions of S1-pNS at the end of Priming (**Fig. 7a,b**). When dendrites were pooled across tasks, subsequent remodeling was enriched near these earlier sites (median NNI = 0.79, n = 59 dendrites, *P* = 0.002, **Fig. 7c**). Thus, dendritic neighborhoods associated with the stabilization of new spines during initial learning remained preferential sites of structural change as mice adapted the practiced action.

**Figure 7.**
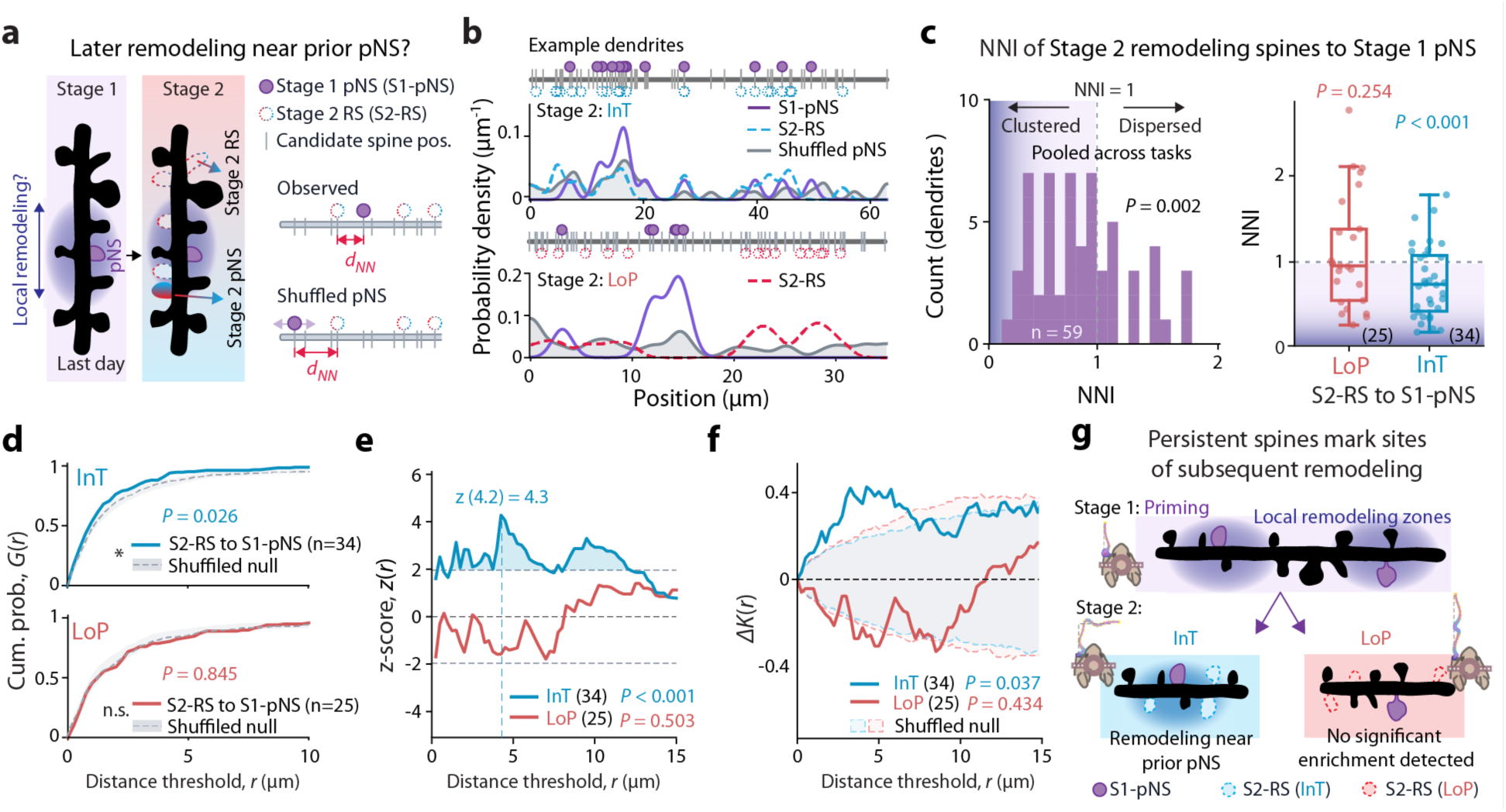
Persistent new spines mark sites of subsequent remodeling. **a,** Nearest-neighbor analysis of Stage 2 remodeling spines (S2-RS, dashed outlines) relative to the sites of persistent new spines established during Priming (S1-pNS, filled purple circles). Gray ticks mark candidate spine positions and d_NN_ denotes the nearest-neighbor distance. Within-dendrite permutations preserved occupied spine positions. **b,** Spine positions and probability densities for S1-pNS, S2-RS and shuffled pNS on example dendrites during inward turn (InT, blue, top) and long push (LoP, red, bottom) learning. **c,** Nearest-neighbor indices (NNI) pooled across tasks (left) and by task (right). Points represent dendrites. Box plots follow Fig. 6c. One-sided Wilcoxon signed-rank tests of log₂(NNI) against zero assessed clustering relative to the matched null, both overall (*n* = 59 dendrites, median NNI = 0.79, *P* = 0.002) and separately for LoP (*n* = 25, median = 0.95, *P* = 0.254) and InT (*n* = 34, median = 0.74, *P* < 0.001). A two-sided Mann–Whitney *U* test compared the tasks (*U* = 548, *P* = 0.060). **d,** Cumulative nearest-neighbor distributions *G*(*r*) for InT (top) and LoP (bottom). **e,** Standardized deviations *z*(*r*) of *G*(*r*) from the shuffled mean, as in Fig. 6e. During turn learning, *z*(*r*) peaked at 4.3 at a distance of 4.2 μm. Shading marks *z*(*r*) > 2 and horizontal dashed lines mark ±2. **f,** Cross-*K* excess *ΔK*(*r*) relative to the shuffled median. Bands in d and f span the 5th–95th percentiles of the shuffled curves for each task, centered on the shuffled median in f. One-sided global Monte Carlo tests used 1,000 permutations. For InT and LoP, respectively, *P* = 0.026 and 0.845 in d, *P* < 0.001 and *P* = 0.503 in e, and *P* = 0.037 and 0.434 in f. **g,** Schematic of local remodeling near S1-pNS sites during InT. Enrichment was not detected during LoP. \**P* < 0.05. n.s., not significant.

This spatial association was particularly evident during InT learning. Remodeling sites were enriched near S1-pNS in InT (median NNI = 0.74, n = 34 dendrites, *P* < 0.001), whereas the median NNI in LoP was 0.95 (n = 25 dendrites, *P* = 0.254). The direct comparison between tasks yielded U = 548 (*P* = 0.060, two-sided Mann–Whitney U test, **Fig. 7c**).

During turn learning, the cumulative nearest-neighbor distribution showed an excess of short distances relative to the matched null (*P* = 0.026, **Fig. 7d**). The standardized deviation peaked at 4.2 μm (z = 4.3, *P* < 0.001, **Fig. 7e**), and cross-K analysis also supported local enrichment (*P* = 0.037, **Fig. 7f**). Together, these analyses indicate that structural remodeling associated with learning the turn was concentrated within a few micrometers of sites established during prior learning.

We then asked whether these neighborhoods also accommodated new connections that persisted through subsequent learning. Spines that formed during Stage 2 and survived to its end (S2-pNS) were preferentially located near S1-pNS sites during InT (median NNI = 0.84, n = 29 dendrites, *P* = 0.017). The median NNI was 1.14 in LoP (n = 17 dendrites, *P* = 0.609) and 0.92 across tasks (n = 46 dendrites, *P* = 0.059; **Extended Data Fig. 8c,d**).

These findings reveal spatial continuity in structural plasticity across successive stages of motor learning. When dendrites were pooled across tasks, remodeling during subsequent learning was concentrated near sites where new spines had stabilized during Priming. This spatial association was particularly evident during turn learning, when these neighborhoods also accommodated new spines that persisted. Together, these observations suggest that dendritic regions shaped by prior learning can incorporate lasting synaptic additions as an established movement is adapted to a new goal (**Fig. 7g** and **8**).

**Figure 8.**
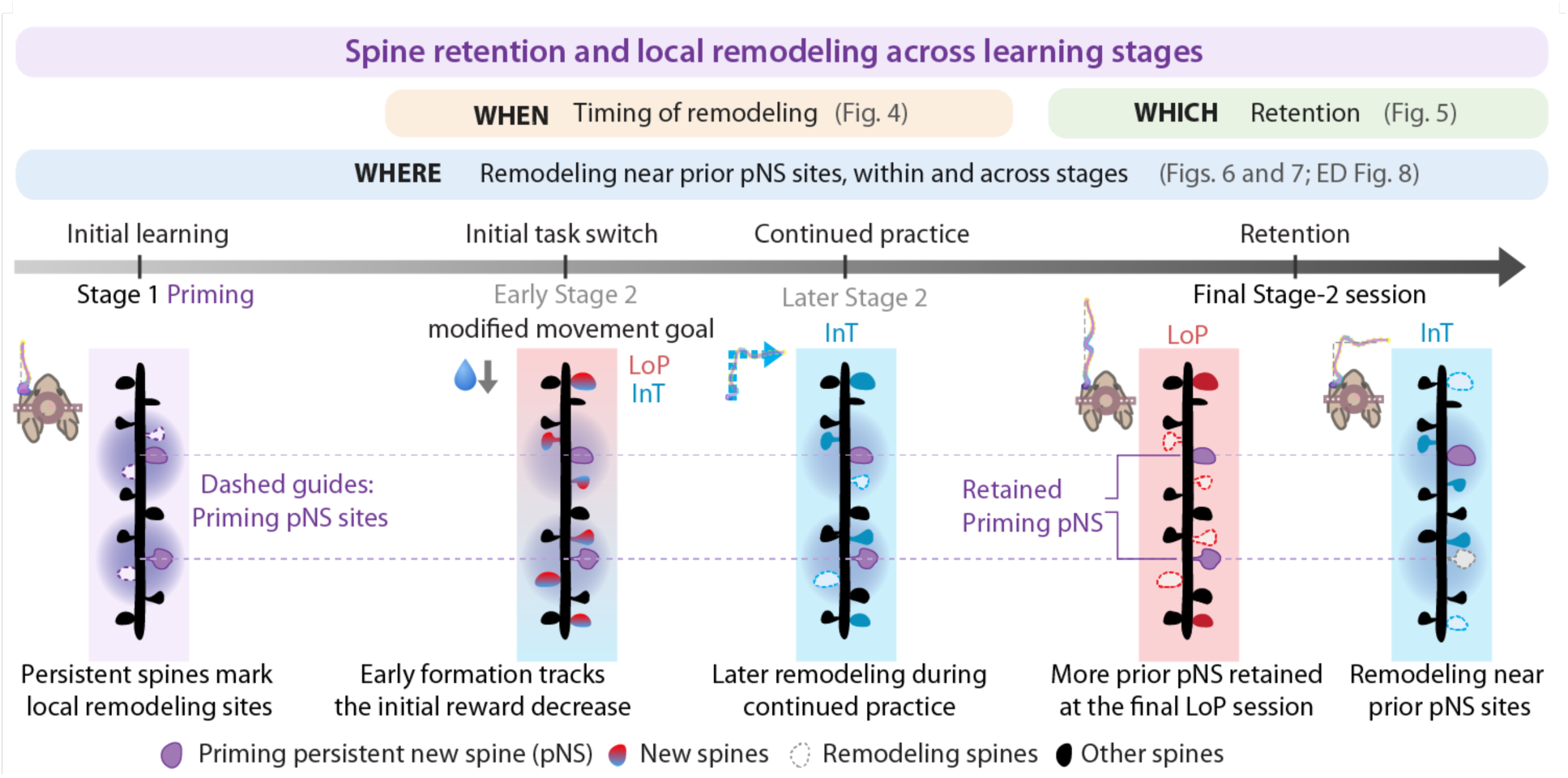
Retention of prior synaptic structure and local spine remodeling across stages of motor learning. The schematic follows a dendritic segment from Priming (Stage 1) through the task switch and continued practice (Stage 2). The final session is shown separately for the long push (LoP) and inward turn (InT) tasks. Purple circles mark persistent new spines formed during Priming (S1-pNS). Purple shading and dashed horizontal guides track their sites. Red and blue circles mark new spines formed during LoP and InT, respectively. Dashed circles mark remodeling sites and black circles indicate other spines. **When** (Fig. 4). Mice with larger drops in successful-trial counts at the switch showed higher early spine formation rates. Remodeling continued as mice refined the modified movement. **Which** (Fig. 5e and **Extended Data** Fig. 6c). LoP mice retained a larger fraction of S1-pNS than InT mice by the final session. New spines formed during Stage 2 showed greater survival six days after formation in mice whose successful-trial counts initially fell than in those whose counts rose. **Where** (Figs. 6 and 7 and **Extended Data** Fig. 8). Spine remodeling was enriched near S1-pNS sites during Priming and again during Stage 2. During InT, persistent new additions were also enriched near these sites. Spine numbers and positions are illustrative. Selective retention of earlier spines and local remodeling around them may allow dendrites to incorporate new inputs as a familiar action is adapted to a new goal.

## Discussion

Our findings suggest that motor cortex adapts a familiar action by selectively retaining connections established during prior learning while incorporating new inputs within dendritic neighborhoods shaped by that experience (**Fig. 8**). The initial disruption of reward acquisition was associated with renewed spine formation, whereas preserving the direction of the practiced movement was associated with greater retention of earlier spines. When dendrites were pooled across tasks, subsequent remodeling was concentrated near the sites of spines stabilized during Priming. During turn learning, these neighborhoods also accumulated new spines that persisted. Because neighboring inputs can interact nonlinearly on a dendritic branch^31,32,38,44^, this spatial organization could allow established and newly acquired inputs to cooperate in generating a modified action. Dendrites may therefore provide a structural framework for preserving useful components of an existing skill while integrating new ones.

The two tasks exposed a striking dissociation between reproducing a movement and achieving its goal. Both doubled the prescribed path length. Mice extending the push initially reproduced the practiced trajectory more closely than those learning the turn, yet succeeded on a smaller fraction of attempts. Repetition can bias movements toward a practiced direction^4^, and trajectory control and task success can improve at different rates^6^. Here, a deviation toward the body could bring the joystick closer to the turn target. For mice extending the push, even a perfectly reproduced 4-mm movement fell short. They had to continue pushing past the point at which they had previously earned a reward. The change in what earned a reward was also reflected in spine formation. During Priming, mice that completed more successful trials formed spines at higher rates. After the switch, larger drops in successful-trial counts relative to each mouse’s baseline were associated with higher formation rates. In mice whose counts fell, formation rose from late Priming to early practice on the new task, and a larger fraction of new spines survived for six days than in mice whose counts rose. These observations suggest that structural plasticity can resume when a familiar action loses its effectiveness. Unrewarded attempts can encourage exploration of alternative movements^5,8,45^. Reward-related responses in motor cortex change with learning^46^, and dopaminergic input to this area contributes to skill acquisition^47^. Independently varying reward probability and movement demands could separate the contributions of reward prediction errors^48,49^ and movement exploration to spine formation.

The task with lower initial success also showed greater retention of earlier spines. By day 6, mice extending the push retained nearly four-fifths of the spines established during Priming, compared with just over half in mice learning the turn. Stabilization of new motor cortical spines predicts further gains with practice^26^, and selectively shrinking potentiated spines can disrupt an acquired movement^28^. Inputs supporting the original direction may remain useful even when mice must push twice as far. Motor cortical populations can reassign existing activity patterns to new movements and develop new patterns with extended practice^50,51^. Retaining a subset of inputs while changing their neighbors offers a structural basis for combining these two modes of adaptation.

The training history of individual spines helps explain where subsquent remodeling occurs. When mice switch from reaching to handling capellini after a single day of training, new spines rarely cluster with those formed during reaching^36^. Here, mice mastered the push before the switch, allowing us to identify the subset of new spines that persisted through acquisition. When dendrites were pooled across tasks, subsequent spine formation and elimination were concentrated near the positions these spines occupied at the switch. This association was particularly evident during turn learning, when new spines that survived to the end of training were also enriched nearby.

The contrasting patterns of retention and local remodeling raise an intriguing possibility. Extending a practiced movement may rely more heavily on preserving established inputs, whereas introducing a new directional component may favor the recruitment of additional inputs near those supporting the original action. Consistent with this interpretation, LoP mice retained a larger fraction of earlier spines, whereas local enrichment of subsequent remodeling was detected during InT but not LoP. The smaller number of dendrites sampled in LoP may also have limited our ability to detect local enrichment. Determining whether the degree of movement modification influences the balance between synaptic retention and local recruitment could help explain how existing circuits accommodate new behavioral demands.

Several local mechanisms could link successive rounds of plasticity. Potentiation can lower the threshold for plasticity at neighboring synapses^33–35^, promote local spine formation^52^ and weaken nearby inactive inputs^53^. In motor cortex, spine formation and elimination depend in part on local coactivity^38–40^, and increases in synaptic AMPA receptor levels can cluster along dendrites during learning^54^. These interactions could favor the stabilization of new inputs that are repeatedly active together with retained ones. A branch’s history may matter even before training begins. Pretraining turnover predicts future sites of spine formation in retrosplenial cortex^41^, and remodeling recurs within local regions during rule switching in secondary motor cortex^43^. Measuring turnover before Priming would help distinguish a pre-existing propensity for plasticity from one acquired through practice.

The transition from pushing to turning offers a precise test of how neighboring inputs might cooperate. Motor learning reorganizes cortical activity^9,10,23^ and corticostriatal circuits^55,56^, selectively strengthening inputs to neurons recruited by the skill^57^. Cortical and thalamic inputs to motor cortex undergo distinct changes during acquisition^29,58–60^. Within a neuron, branch-specific calcium signals and inhibition influence which inputs undergo plasticity^61–63^, and tuft dendrites contribute to flexible learning^64^. If nearby inputs link successive components of an action, retained spines active during the forward push should become coactive with new neighbors as the paw approaches the turn. Imaging both sets of spines during the original and modified actions would reveal whether this coordination emerges specifically at the transition between movement components.

Our findings identify a candidate dendritic substrate for selective retention and local updating, two operations central to continual learning. Elastic weight consolidation (EWC) and synaptic intelligence constrain changes to parameters important for earlier tasks^15,16^. In sparse networks, neuro-inspired stability–plasticity adaptation (NISPA) preserves established pathways while rewiring plastic connections to learn new tasks^65^. Our observations in motor cortex reveal a spatial association between the sites of spines stabilized during earlier learning and subsequent structural remodeling along the same dendrites. During turn learning, this association extended to newly formed spines that persisted. In models with active dendrites^66,67^, local rewiring can organize synapses into clusters^68^ and dendritic gating can separate overlapping representations^69,70^. A testable prediction for NeuroAI^71,72^ is that, given the same number of protected connections and synaptic updates, concentrating plasticity near retained inputs on branches shared by related tasks will improve transfer compared with distributing those updates randomly. Our findings suggest that the spatial organization of plasticity may itself be a computational resource for continual learning, allowing previously acquired connections to support the integration of new knowledge.

## Acknowledgments

We thank Dr. Yi Zuo for her insightful suggestions and all members of the Yu-Wei Wu laboratory for helpful discussions. We also thank Dr. Mark J. Wagner for assistance with the joystick manipulandum and the machine shop at the Institute of Physics, Academia Sinica, for fabricating components. Y.-W.W. received the Academia Sinica Career Development Award (AS-CDA-110-L05) and support from the Ministry of Science and Technology, Taiwan (MOST 111-2321-B-001-011 and MOST 110-2321-B-001-012), and the National Science and Technology Council, Taiwan (NSTC 114-2321-B-001-005, NSTC 113-2321-B-001-012 and NSTC 112-2321-B-001-007). The Institute of Molecular Biology, Academia Sinica, also supported this work through the SPP in 2024 and 2025.

## Author contributions

P.A. and Y.-W.W. conceived and designed the experiments. P.A. developed the behavioral control and data-analysis pipelines and conducted the behavioral and imaging analyses. Y.-W.W. and S.-Y.C. constructed the joystick manipulandum system. P.A. modified the NI LabVIEW code to implement the two-stage continual motor learning task. P.-Y.W., Z.-*B*.*T*., *T*.-H.L., P.A. and Y.-W.W. contributed to animal breeding and colony maintenance. P.A. and Y.-W.W. wrote the manuscript.

## Methods

The Institutional Animal Care and Use Committee of Academia Sinica approved all experimental protocols. We used male and female mice aged 2–4 months, including Fos-CreER^T^^2^ (TRAP2, JAX 030323)^73^ and Ai9 (JAX 007909)^74^ mice. We housed mice on a reversed 12-h light/12-h dark cycle and conducted behavioral and imaging experiments during the active phase. To label cortical neurons sparsely, we administered tamoxifen (100 mg/kg, Sigma) intraperitoneally two weeks before training. We implanted a chronic 3-mm cranial window^75^ over the right primary motor cortex (MOp) under isoflurane anesthesia. After one week of recovery, mice received 1 mL of water per day and trained on a joystick task^76^. During Priming, mice learned a 4-mm forward push. Expert mice selected for Stage 2 were randomly assigned to the inward turn (InT) or long push (LoP) task. We repeatedly imaged dendrites 10–100 μm below the dura under isoflurane anesthesia using a FemtoSmart Duo two-photon microscope (Femtonics) with a 20× water-immersion objective (numerical aperture 1.0, Olympus XLUMPLFLN). We excited tdTomato at 1,070 nm and collected image stacks at 0.5-μm intervals. We annotated spines in ImageJ (NIH)^77^ and extracted their positions using Simple Neurite Tracer^78^ and custom Groovy scripts. We aligned joystick trajectories sampled at 200 Hz to movement onset and quantified trajectory similarity using Pearson’s *r*. We assessed spine clustering with within-dendrite permutations and analyzed the data in MATLAB, Prism 10 and Python. The Supplementary Information provides detailed methods and describes the statistical models. Data are shown as mean ± s.e.m. unless otherwise indicated.

