## Supplementary Information for "Persistent spines mark sites of future plasticity during continual motor learning"

Correspondence to Yu-Wei Wu (wuyuwei@as.edu.tw)


#### Extended Data figures and legends


| | | |
|---|---|---|
| Fig. 1 | Joystick setup and trial counts | 2 |
| Fig. 2 | Learner groups during Priming | 3 |
| Fig. 3 | Expert templates and trajectory similarity | 4 |
| Fig. 4 | Dendritic length and spine density | 5 |
| Fig. 5 | Retention of new spines across learning stages | 6 |
| Fig. 6 | Spine survival and the initial change in reward acquisition | 7 |
| Fig. 7 | Dendritic spine maps across the task switch | 8 |
| Fig. 8 | Spatial relationships among persistent new spines | 9 |


#### Resources, methods and references


| | |
|---|---|
| Key resources table | 10 |
| Resource availability | 11 |
| Experimental model and subject details | 11 |
| Method details | 11 |
| Quantification and statistical analysis | 13 |
| SI References | 16 |

### Extended Data figures and legends

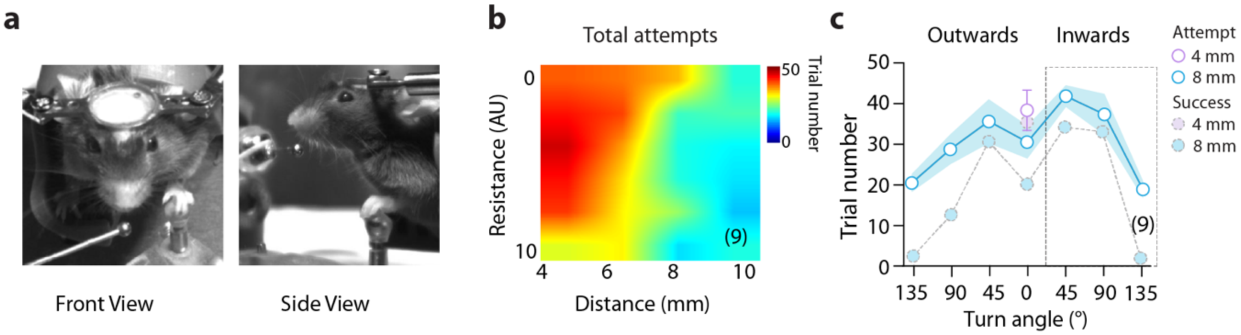


#### Extended Data Figure 1 | Joystick setup and trial counts across movement conditions.

**a,** Front (left) and side (right) views of a head-fixed mouse operating the joystick with its left forepaw. A port delivered water rewards. **b,** Number of attempted trials as a function of joystick displacement and resistance (arbitrary units). Warmer colors indicate more attempts. **c,** Attempted trials (solid line, open symbols) and successful trials (dashed line, filled symbols) across turn angles for 8-mm paths. Purple symbols at 0° mark the 4-mm Priming condition. The dashed rectangle encloses inward turns. Shading and error bars indicate s.e.m. around the mean. In b and c, $n = 9$ mice tested in 5-min probe sessions after reaching the Priming criterion.

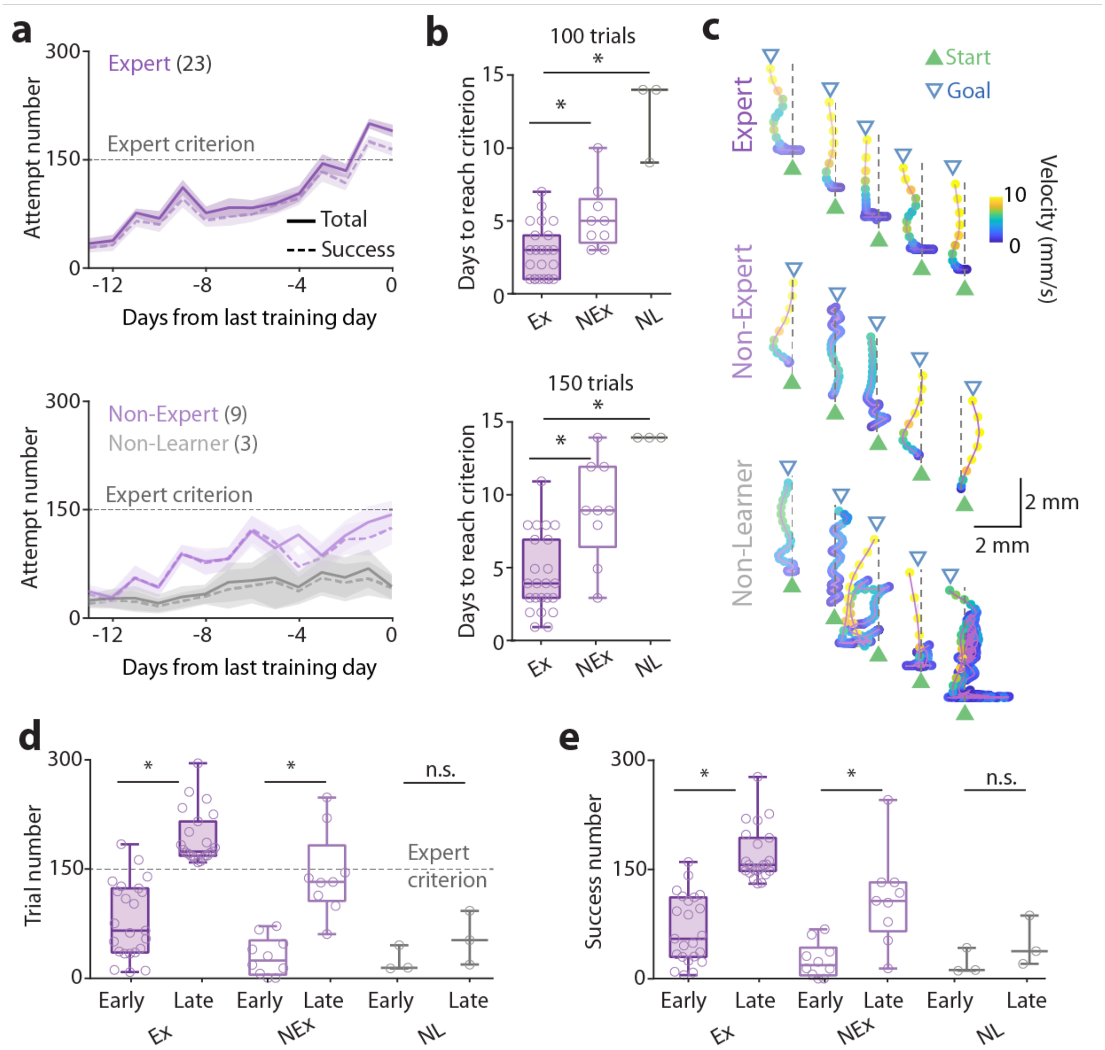


**Extended Data Figure 2 | Learner groups during Priming.**

**a,** Daily counts of attempted (solid lines) and successful (dashed lines) trials in experts (Ex, purple, $n = 23$ mice), non-experts (NEx, lavender, $n = 9$ mice) and non-learners (NL, gray, $n = 3$ mice). Day 0 is the final Priming session. Curves and shading show mean ± s.e.m. Horizontal dashed lines in a and d mark 150 attempts per session. The expert criterion required at least 150 attempts on two consecutive days. **b,** Days to the 100-attempt (top) and 150-attempt (bottom) thresholds. NL mice did not meet the 150-attempt criterion and are plotted at day 14. Kruskal–Wallis tests detected differences among groups ($P < 0.05$). Brackets mark pairwise comparisons using two-sided Wilcoxon rank-sum tests with Bonferroni correction. **c,** Representative trajectories for each group, color-coded by velocity (mm/s). Green and blue triangles mark the start and goal, respectively. Dashed lines show the prescribed path. Scale bars, 2 mm. **d,e,** Attempted (d) and successful (e) trials in early and late Priming sessions. Within-group comparisons used Friedman tests. In b, d and e, points represent mice, boxes show medians and interquartile ranges and horizontal bars identify the comparisons. *$P < 0.05$. n.s., not significant.

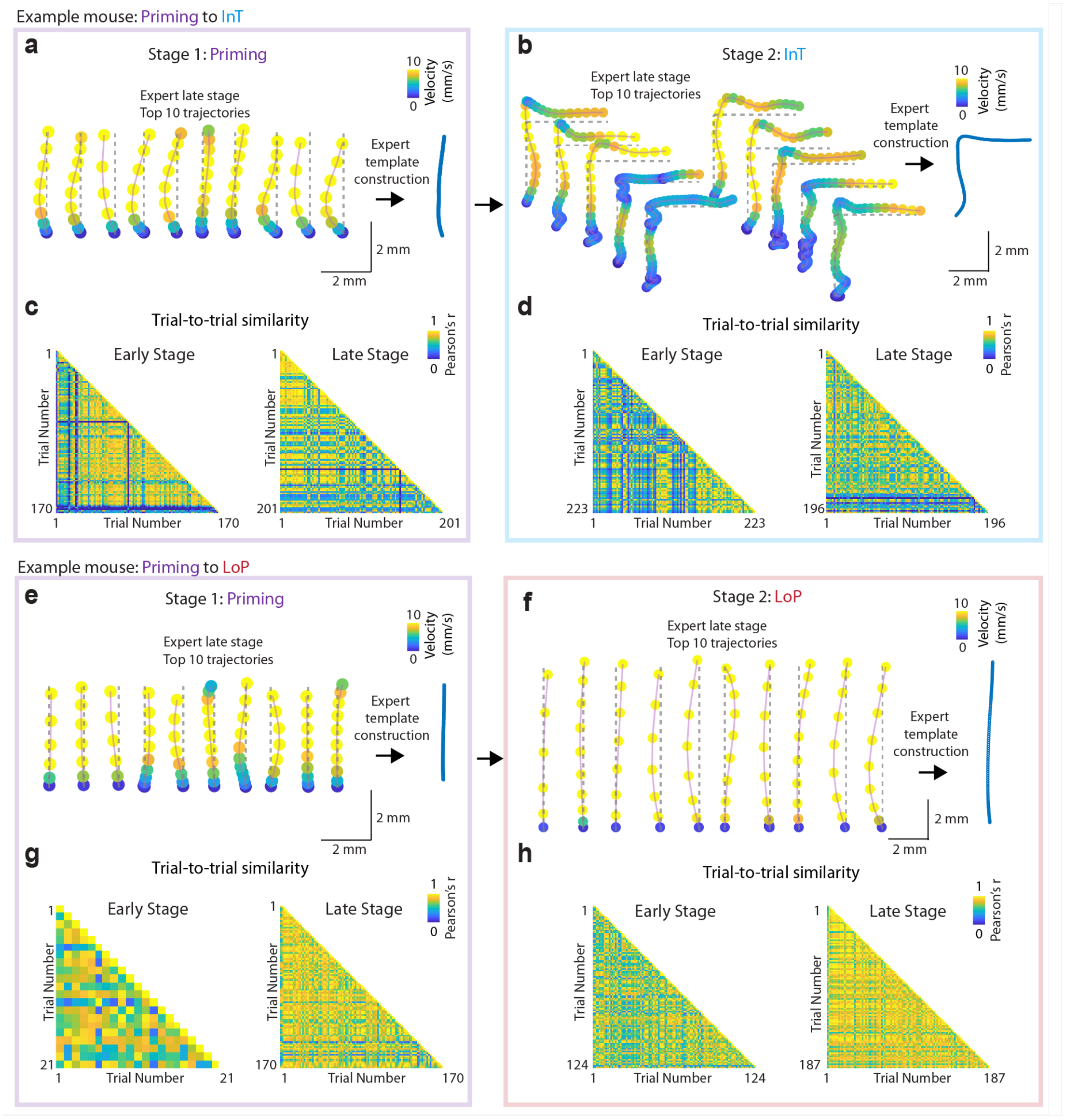


**Extended Data Figure 3 | Expert templates and trial-to-trial similarity across stages.**

**a,b,** Expert templates for Priming (a) and the inward turn (InT, b) in one mouse. **e,f,** Corresponding examples for Priming (e) and the long push (LoP, f) in a second mouse. For each mouse and task, we averaged the 10 late-training trajectories with the smallest lateral deviations to obtain the expert template (blue trace at right). Colors along individual trajectories indicate joystick velocity (mm/s). Gray dashed lines show prescribed paths. Scale bars, 2 mm. **c,d,g,h,** Trial-to-trial similarity in early (left) and late (right) sessions of Priming (c,g), InT (d) and LoP (h). Each matrix shows the lower triangle of the pairwise Pearson correlations between trajectories recorded within one session. Axis endpoints give the number of trials included. The similarity curves and summary measurements in Fig. 2f–j were calculated using each mouse’s expert template for the corresponding task. Changes across the task transition were calculated from differences between the resulting task-specific similarity scores.

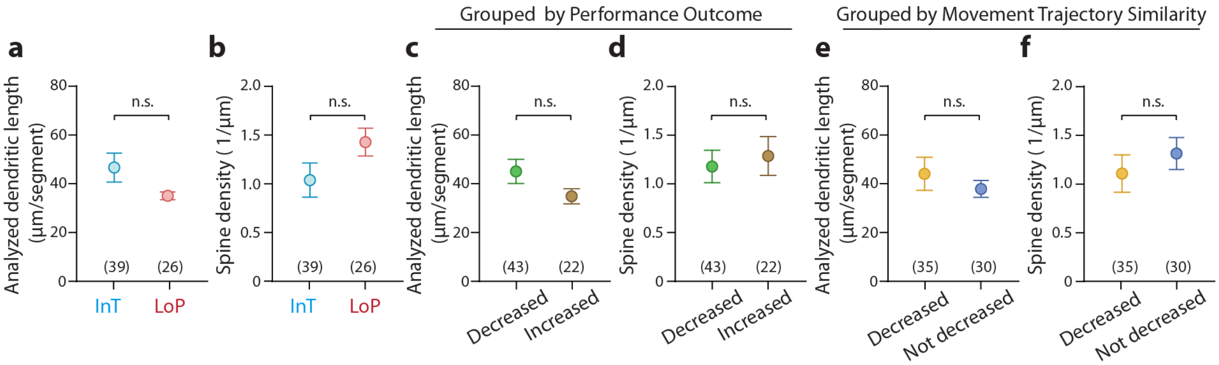


#### Extended Data Figure 4 | Dendritic length and spine density across tasks and behavioral groups.

**a,b,** Analyzed dendritic length per segment (a, μm) and spine density (b, $\mu m^{-1}$) in mice learning the inward turn (InT, 39 dendrites from 6 mice) or long push (LoP, 26 dendrites from 6 mice). **c,d,** The same measurements grouped by whether successful-trial counts decreased (43 dendrites from 7 mice) or increased (22 dendrites from 5 mice) at the task switch. **e,f,** Corresponding measurements grouped by whether trajectory similarity decreased (35 dendrites from 5 mice) or did not decrease (30 dendrites from 7 mice). Numbers in parentheses indicate dendrites. Points and error bars show mean ± s.e.m. Brackets indicate two-sided Mann–Whitney *U* tests between groups. n.s., not significant.

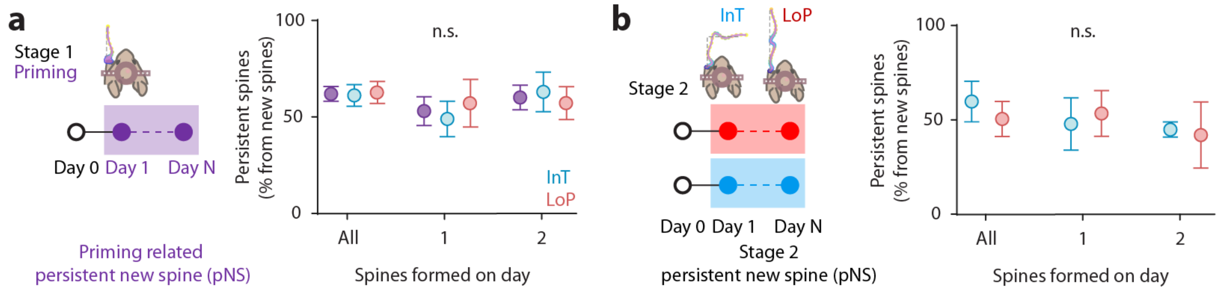



**Extended Data Figure 5 | Retention of new spines formed during Priming and Stage 2.**

**a,** Identification of persistent new spines (pNS) during Priming (left) and percentage of new spines retained through the end of Priming (right). Purple points show the pooled cohort across tasks. Blue and red points show mice subsequently assigned to the inward turn (InT) and long push (LoP) tasks, respectively. **b,** Corresponding analysis of spines formed during Stage 2 and retained through the end of that stage. In each schematic, day 0 marks baseline and day N marks the final imaging session of the indicated stage. The plots show all early additions combined (All) and separate cohorts grouped by the day of first appearance (1 or 2). The imaging cohort comprised 6 mice per task. Data are mean ± s.e.m. Two-sided comparisons between InT and LoP groups detected no significant differences in either stage. n.s., not significant.

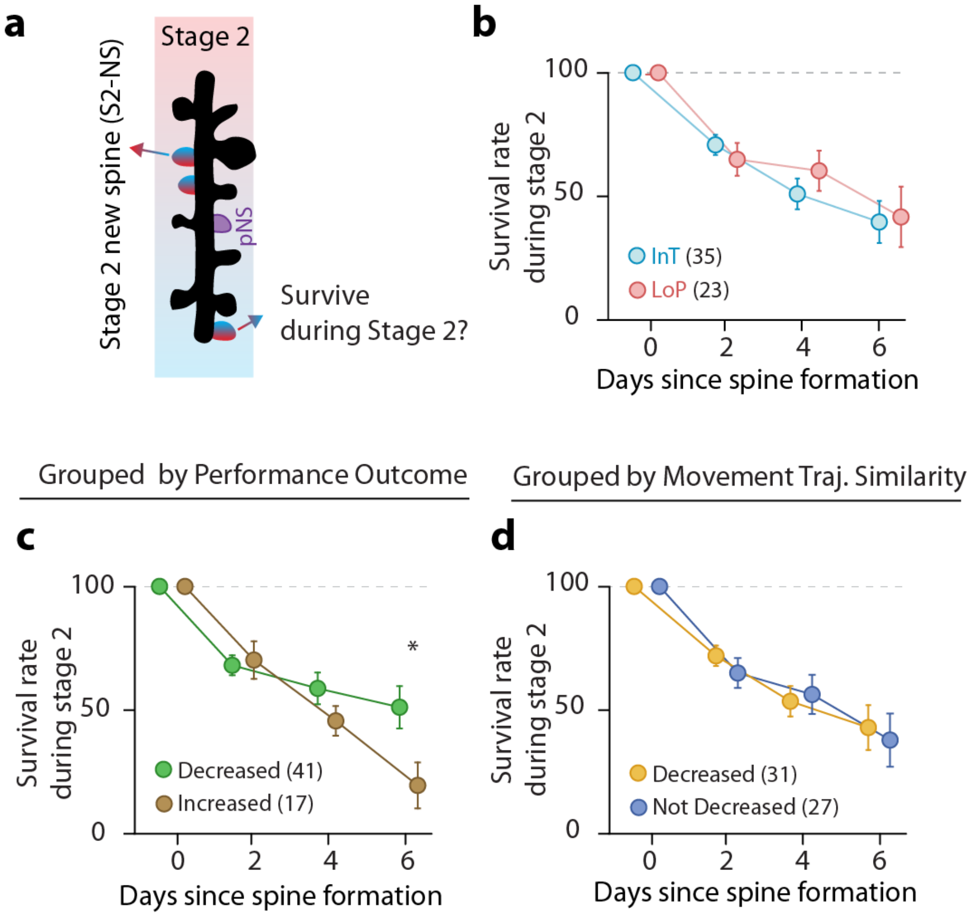


**Extended Data Figure 6 | Survival of new spines formed during Stage 2 varies with the initial change in reward acquisition.**

**a,** New spines formed during Stage 2 (S2-NS) and persistent new spines established during Priming (purple). **b–d,** Survival (%) of S2-NS by time since formation. Day 0 marks the first appearance of each spine (100% survival). Survival was pooled across formation cohorts. Each analysis included 58 dendrites from 12 mice. Rank-based repeated-measures mixed models included group, day and their interaction, with a random intercept for each dendrite. Survival varied with day in all three analyses ($P < 0.001$). **b,** Grouping by task, with 35 dendrites from 6 mice learning the inward turn (InT) and 23 from 6 mice learning the long push (LoP) (task, $P = 0.48$, task-by-day interaction, $P = 0.40$). **c,** Grouping by the initial change in successful-trial count at the task switch. Survival trajectories differed between mice whose counts decreased (41 dendrites from 7 mice) and those whose counts increased (17 dendrites from 5 mice, group-by-day interaction, $F = 5.22$, $P = 0.0066$). Six days after formation, survival was higher in the former group ($51.3 \pm 8.6\%$ versus $19.4 \pm 9.4\%$, two-sided Mann–Whitney $U$ test, $P = 0.031$). **d,** Grouping by the initial change in trajectory similarity. Similarity decreased in 5 mice (31 dendrites) and did not decrease in 7 mice (27 dendrites). The group and group-by-day interaction terms yielded $P = 0.38$ and $P = 0.64$, respectively. Numbers in parentheses in the plots indicate dendrites. Data are mean ± s.e.m. *$P < 0.05$.

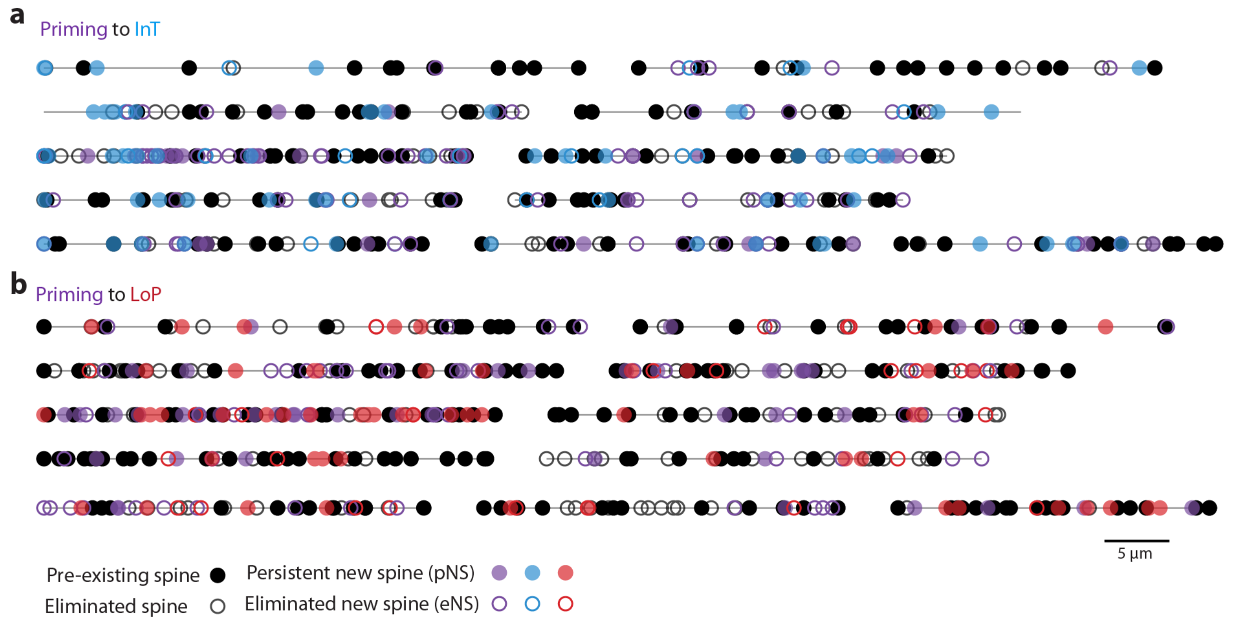



#### Extended Data Figure 7 | Dendritic spine maps across the transition from Priming to Stage 2.

**a,b,** Representative dendritic segments from mice that learned the inward turn (InT, a) or long push (LoP, b) after Priming. Each horizontal line represents one segment and each circle marks a spine position. Filled black circles indicate retained pre-existing spines and open gray circles indicate eliminated pre-existing spines. Purple circles mark spines formed during Priming. Blue and red circles mark spines formed during InT and LoP, respectively. Filled colored circles indicate new spines that persisted to the end of imaging, and open colored circles indicate new spines that were subsequently eliminated. Scale bar, 5 μm.

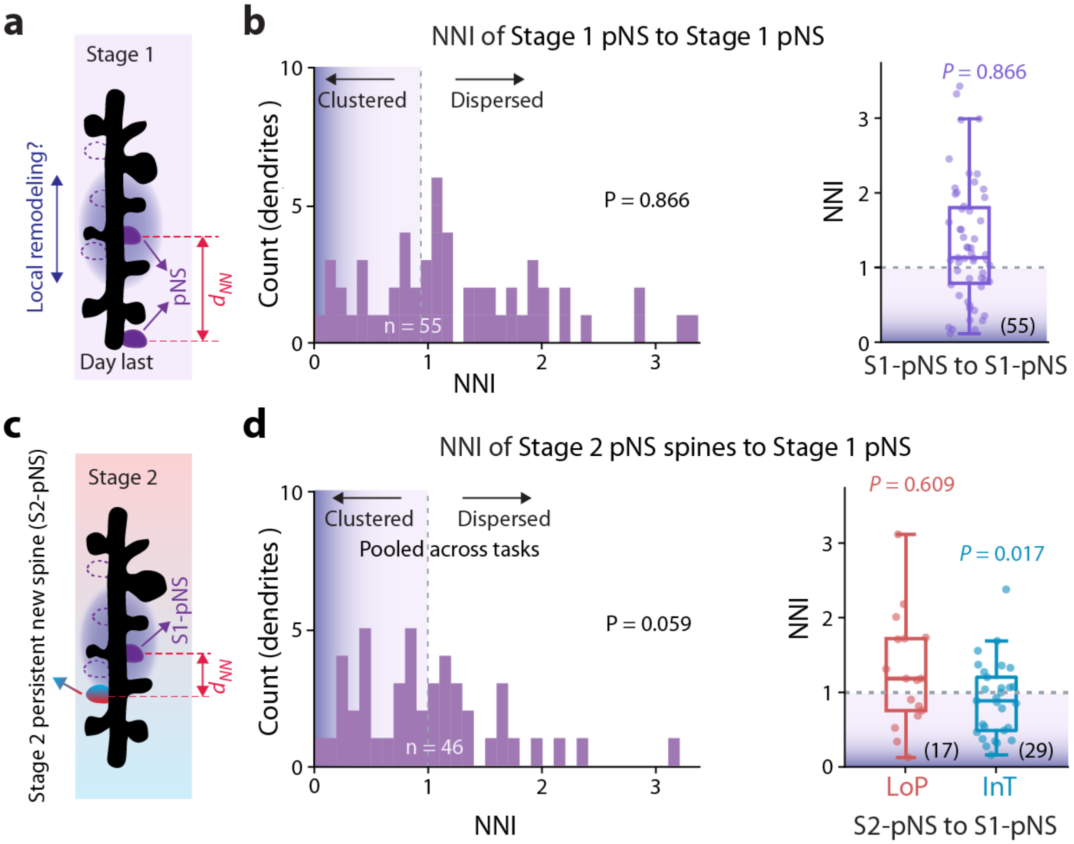


**Extended Data Figure 8 | Spatial relationships among persistent new spines within and across learning stages.**

**a,** Distance from each persistent new spine formed during Priming (S1-pNS) to its nearest other S1-pNS on the same dendrite. **b,** Histogram (left) and box plot (right) of the nearest-neighbor index (NNI), the observed mean nearest-neighbor distance divided by the mean shuffled distance. Across 55 dendrites with at least two S1-pNS, the median NNI was 1.14. We detected no clustering among S1-pNS ($P = 0.866$). **c,** Distance from each persistent new spine formed during Stage 2 (S2-pNS) to the nearest S1-pNS site. **d,** NNI for dendrites with both spine classes, pooled across tasks (left, $n = 46$ dendrites, median NNI = 0.92, $P = 0.059$) and by task (right). S2-pNS clustered near S1-pNS sites during inward turn learning (InT, $n = 29$, median = 0.84, $P = 0.017$). The corresponding median for long push learning was 1.14 (LoP, $n = 17$, $P = 0.609$). A two-sided Mann–Whitney $U$ test compared tasks ($P = 0.12$). In b and d, shaded regions indicate NNI < 1. Points represent dendrites from expert mice. Boxes show medians and interquartile ranges. One-sided Wilcoxon signed-rank tests of $\log_2(\text{NNI})$ against zero assessed clustering relative to 1,000 within-dendrite label permutations.

### Key resources table

| Resource | Source | Identifier or version |
| --- | --- | --- |
| **Chemicals, peptides, and recombinant proteins** | | |
| Tamoxifen | Merck Sigma-Aldrich | Cat# 6278 |
| Potassium chloride | Merck | 104936 |
| Sodium chloride | AMRESCO | 241 |
| Calcium chloride dihydrate | Merck | 102382 |
| Sodium bicarbonate | Merck | 1.06329.0500 |
| Tris-HCl | BioShop | TRS002.500 |
| Sunflower oil | — | — |
| 100% ethyl alcohol | — | — |
| **Experimental models: Organisms/strains** | | |
| Mouse: Fostm2.1(icre/ERT2)Luo/J (Fos2A-iCreER, TRAP2) | The Jackson Laboratory | JAX# 030323; RRID:IMSR_JAX:030323 |
| Mouse: B6.Cg-Gt(ROSA)26Sortm9(CAG-tdTomato)Hze/J (Ai9) | The Jackson Laboratory | JAX# 007909; RRID:IMSR_JAX:007909 |
| Mouse: Thy1-YFP | — | — |
| **Software and algorithms** | | |
| ImageJ | NIH | NA |
| Prism | GraphPad | 10 |
| Illustrator | Adobe | NA |
| SNT | https://github.com/morphonets/SNT[78] | NA |
| MATLAB | MathWorks | NA |
| Python | Python Software Foundation | NA |
| SciPy | SciPy | NA |
| statsmodels | statsmodels | NA |
| LabVIEW | NI | NA |
| Groovy | Apache Groovy | NA |
| **Other** | | |
| Millet seeds | — | — |

NA indicates an unspecified software version. A dash indicates that the source or identifier was not reported.

### Resource availability

#### Lead contact

Please direct requests for resources and reagents to the lead contact, Yu-Wei Wu (wuyuwei@as.edu.tw).

#### Materials availability

This study did not generate new unique reagents.

#### Data and code availability

The lead contact will share the data reported in this study upon request. Inquiries about custom analysis code should also be directed to the lead contact.

### Experimental model and subject details

#### Mice

The Institutional Animal Care and Use Committee of Academia Sinica approved all experimental protocols. Mice were housed on a reversed 12-h light/12-h dark cycle. We scheduled experiments at consistent times each day to limit circadian and sleep-related effects[37,79]. Behavioral testing took place between 8 a.m. and 2 p.m., and imaging began at or after 2 p.m. We used male and female mice aged 2–4 months. The lines used for morphological imaging included Fos-$CreER^{T2}$ (TRAP2, JAX 030323)[73] and Ai9, a loxP-STOP-loxP (LSL)-tdTomato reporter line (JAX 007909)[74].

### Method details

#### Tamoxifen administration

Tamoxifen (Sigma) was dissolved at 100 mg/mL in a mixture of absolute ethanol (10% vol/vol) and sunflower oil (90% vol/vol). Each mouse received an intraperitoneal injection (i.p.) of tamoxifen at a dose of 100 mg/kg two weeks before behavioral training to achieve sparse labeling of layer 2/3 and layer 5 cortical neurons.

#### Cranial window surgery

When the mice were 2 months old, we implanted a glass window over the right primary motor cortex (anteroposterior, +1, mediolateral, +1) as previously described[75]. The mice were anesthetized using isoflurane and a 3-mm-wide craniotomy was performed. Excess blood was rinsed using mammalian Ringer’s solution (in mM, NaCl 154, KCl 5.6, $NaHCO_3$ 2.5, $CaCl_2$ 2.2 and Tris-HCl 2, pH 7.4). A custom double coverslip (3 mm and 5 mm) was then carefully placed on top of the dura within the craniotomy (3-mm side facing down) with mild compression of the brain. At the end of the cranial window surgery, a custom-made head plate was attached to the skull to fix the head to the microscope stage during subsequent imaging. The mice were allowed to recover for one week before behavioral experiments or imaging.

#### Two-stage continual motor learning task

Mice received 1 mL of water per day. We habituated them to handling with millet seeds and trained them to hold the joystick with the left forepaw and receive water rewards. During habituation (2–6 days), the joystick was fixed in a comfortable position. Daily sessions lasted 30 min. In Stage 1 (Priming), mice learned to push the movable joystick 4 mm forward. The performance criterion was at least 150 trial attempts per session on two consecutive days (**Fig. 3c**). Only expert mice advanced to Stage 2. We randomly assigned 16 expert mice to one of two 8-mm paths (8 mice per task). The inward turn (InT) required a 4-mm forward push followed by a 4-mm turn toward the body midline. The long push (LoP) required an 8-mm forward push. We tracked spines in 6 mice per task. For the movement probes (**Fig. 1d–i** and **Extended Data Fig. 1**), 9 expert mice completed one 5-min session per condition. We varied forward displacement (4–10 mm) and joystick resistance and tested 8-mm paths with turns of 45°, 90° or 135° toward or away from the body midline.

#### In vivo two-photon imaging

Longitudinal in vivo two-photon imaging was performed as previously described[24] in offspring of Fos-$CreER^{T2}$ (TRAP2) mice crossed with Ai9 mice or Ai9 mice carrying the Thy1-YFP transgene[80]. We repeatedly imaged dendrites 10–100 µm below the dura through the cranial window under isoflurane anesthesia. The images were acquired using a Femtonics two-photon microscope system with a galvo scanner and a 20×/1.0 NA water-immersion objective lens. tdTomato was excited with a 1,070-nm laser. Image stacks were acquired at 1,024 × 1,024 pixels with a pixel size of 0.1126 µm in x and y and a *z*-step of 0.5 µm.

### Quantification and statistical analysis

#### Annotation of dendritic spines

We aligned image stacks and adjusted brightness and contrast before manually annotating dendritic spines in ImageJ (NIH)[77]. We traced dendritic shafts with the Simple Neurite Tracer (SNT) plugin[78] and used a custom Groovy script to extract the position of each spine along its parent dendrite. We classified spines that first appeared during a learning stage as new. Those still present at the end of that stage were classified as persistent new spines (S1-pNS for Priming and S2-pNS for Stage 2). We tracked S1-pNS survival from the onset of Stage 2 (**Fig. 5e**). For spines newly formed during Stage 2, we measured survival from the first appearance of each spine (**Extended Data Fig. 6)**.

#### Analysis of dendritic spine clustering

We tested whether remodeling sites or persistent new spines were closer to other persistent new spines than expected by chance, using within-dendrite randomization adapted from previous studies of spine positioning[38,41,42]. We measured the distance from each remodeling site in Priming (S1-RS) or Stage 2 (S2-RS) to the nearest S1-pNS site (**Figs. 6** and **7**). The remodeling analyses combined sites of spine formation and elimination. We also measured distances from each S1-pNS to the nearest other S1-pNS and from each S2-pNS to the nearest S1-pNS site (**Extended Data Fig. 8**).

#### Spatial randomization and nearest-neighbor clustering tests

We represented spine position as the distance along the dendritic shaft (chunk_distance, in µm). For each test spine, we measured the absolute distance to the nearest reference site on the same segment. We excluded self-pairs and coincident positions and averaged the remaining nearest-neighbor distances for each segment.

We generated 1,000 matched permutations per segment by sampling occupied spine positions without replacement, preserving the size of each set. Each permutation yielded one mean nearest-neighbor distance. Sampling from occupied sites preserved dendritic length, spine density and the distribution of available sites.

For each dendrite, the nearest-neighbor index (NNI) was the observed mean distance divided by the mean across permutations. Values below 1 indicate closer proximity than expected by chance. We tested whether $\log_2(\mathrm{NNI})$ was below zero using a one-sided Wilcoxon signed-rank test across dendrites.

To determine the spatial scale of remodeling, we analyzed the cumulative nearest-neighbor distribution $G(r)$, its standardized deviation $z(r)$ from the shuffled mean and the cross-$K$ function[81]. $G(r)$ is the proportion of nearest-neighbor distances no greater than $r$. We calculated $z(r)$ by subtracting the mean of the shuffled $G(r)$ curves at each radius and dividing by their standard deviation. We expressed cross-$K$ excess, $\Delta K(r)$, as the observed cross-$K$ function minus its shuffled median. For each curve, a one-sided global Monte Carlo envelope test[82] ranked the largest deviation above the shuffled median, or the largest $z(r)$, against the corresponding maxima from the permutations. We calculated $P = (\mathrm{k} + 1)/(B + 1)$, where $B = 1,000$ and $k$ is the number of permutations with a maximum at least as large as the observed maximum[83]. Each test combined all radii.

#### Analysis of behavioral performance

We counted each self-initiated trial as an attempt and each trial that reached the goal as a success. Success rate was the fraction of attempts rewarded per session, expressed as a percentage in **Fig. 1f** and a proportion in **Fig. 2e**. Relative difficulty was the Priming success rate minus the test success rate for each mouse (**Fig. 1i**). For **Fig. 4h**, we subtracted the final Priming count of successful trials from the mean daily count over the first two days of Stage 2.

#### Analysis of joystick trajectories

We aligned joystick traces sampled at 200 Hz to movement onset and used the interval from onset to goal attainment to standardize movement duration. Concatenating forward and lateral displacement vectors of T samples each yielded a trajectory vector of length 2T. For each mouse and task, we averaged the 10 late-training trajectories with the smallest lateral deviations to obtain a task-specific expert template. We calculated Pearson’s correlation coefficient ($r$) between each individual trajectory and the corresponding expert template to quantify movement refinement. Separately, we calculated pairwise Pearson correlations between individual trajectories recorded within the same session to construct the trial-to-trial similarity matrices (**Fig. 2f–h** and **Extended Data Fig. 3**).

We compared the final Priming session with the first and last sessions of Stage 2. Trial counts and success rates covered each full session (**Fig. 2d,e**). For all trial-to-template analyses (**Fig. 2f–j**), trajectories were compared with the same mouse’s expert template for the task being performed. For **Fig. 2**i, we averaged similarity over the first 5 min of each session. For **Fig. 2j**, we calculated the change in trajectory similarity by subtracting the final Priming similarity score from the corresponding Stage 2 similarity score, each computed using its own task-specific template. Changes in successful-trial counts were calculated relative to the final Priming session.

#### Statistical analysis

For **Fig. 3**, we modeled ranked spine formation, elimination and turnover rates with group, imaging interval and their interaction as fixed effects and a random intercept for each dendrite. Rank-based repeated-measures models of survival included group, day and their interaction, with a random intercept for each mouse (**Fig. 5e**) or dendrite (**Extended Data Fig. 6b–d**).

We performed statistical analyses in MATLAB (MathWorks), Prism 10 (GraphPad) and Python (SciPy and statsmodels)[84,85]. We used two-sided Wilcoxon signed-rank tests for paired observations and for within-mouse differences relative to zero (**Fig. 1i)**, using the exact distribution for $n \leq 15$. We used two-sided Wilcoxon rank-sum (Mann–Whitney $U$) tests for independent groups. Comparisons among three independent groups used Kruskal–Wallis tests followed by pairwise Wilcoxon rank-sum tests with Bonferroni correction. For survival during Priming (**Fig. 5b,c**), Friedman tests included days 2, 4 and 6, for which all mice contributed data. We excluded day 0 because survival was 100% by definition. We used Pearson’s $r$ for trajectory similarity and Spearman’s $\rho$ for correlations between spine formation and behavioral measures (**Fig. 4b,g,h**).

Data are mean ± s.e.m. unless otherwise specified. Legends identify sample sizes and units of analysis. We based sample sizes on prior spine imaging studies without formal power calculations. Clustering tests against the matched null were one-sided (**Figs. 6** and **7** and **Extended Data Fig. 8**). Between-task tests were two-sided. We set the significance threshold at $P < 0.05$ and report $P$ values in the Results, figure panels or legends.
